# Regulation of a Necrotic Cell Death by a BUBR1-Dependent Signaling Complex During Hyperosmotic Stress

**DOI:** 10.64898/2026.12.09.772688

**Authors:** Zeena Hashem, Magdalena G. Grzemska, Shehreen Amjad, Claire King, Dogan Can Kirman, Hyunjin Noh, Elena Boms, Hoang Son Luu, Adnan K. Mookhtiar, Aastha Acharya, Jie Li, Phoebe Doss, Rebecca Jackson, Katherine Luby-Phelps, Chao Xing, Zhikai Chi, Brian Ruffell, Ayaz Najafov

## Abstract

Disruptions of osmotic homeostasis are linked to the pathogenesis of inflammatory diseases and various types of infections. Our understanding of how human cells sense these disruptions to regulate cell death is limited. Necroptosis is a cell death pathway found to be dysregulated in a range of human diseases. This pathway is mediated by necrosome, a functional amyloid that contains RIPK1 and RIPK3 kinases. Here, we discover mechanisms of how human cells sense hyperosmotic stress to induce a distinct type of programmed necrosis. We find that RIPK3 is activated during hyperosmotic stress in a BUBR1-dependent but RIPK1-independent manner. Hyperosmotic stress drives assembly of a novel functional amyloid that contains RIPK1, RIPK3, BUBR1, and TBK1. We term this novel functional amyloid - osmosome. Unlike that of necrosome, formation of the osmosome is BUBR1-dependent and RIPK1-independent, and it mediates a distinct mode of cell death that is, unlike necroptosis, RIPK1-independent and does not require the RHIM motif of RIPK3, yet is dependent on BUBR1. We find that this form of cell death exhibits a necrotic phenotype but is driven by concurrent activation of MLKL and caspases. Notably, we detected osmosome formation in patient tumors and mouse tumor xenografts, consistent with intra-tumor hyperosmotic stress. In summary, our study identifies a distinct signaling platform that drives a unique form of necrotic cell death, revealing crucial and unexpected mechanistic insights into how human cells sense disruptions in osmotic homeostasis to control cell fate, and identifies novel druggable targets for inhibiting excess cell death in human diseases.

## INTRODUCTION

Necroptosis is a programmed lytic cell death pathway that culminates in a plasma membrane rupture^1^. Necroptosis is induced by a pore-like structure that forms upon oligomerization of a pseudokinase called MLKL, which is activated when it is phosphorylated by RIPK3 and other upstream kinases^2–11^. Necroptosis activation has been linked to inflammatory diseases, including viral and bacterial infections, inflammatory bowel disorders, and cancer^10,12–16^. Necroptosis is induced during cellular sensing of microbial presence via host-pathogen protein-protein interactions and by the presence of microbe-specific molecules, such as lipopolysaccharides and specific nucleic acids^17–19^. The mechanisms regulating the necroptosis machinery during hyperosmotic stress and its role in the host response to infections remain elusive.

Phase separation shifts proteins into an insoluble state, driving the formation of functional amyloids - large assemblies with homeostatic roles^20,21^. Necroptosis is mediated by a detergent-insoluble functional amyloid called necrosome^22–24^. Whether signaling driven by a functional amyloid assembly plays a role in cell death during hyperosmotic stress remains unclear.

Hyperosmotic stress plays a role in the pathogenesis of several human diseases, including cardiovascular diseases, inflammatory bowel disorders, diabetes-induced blindness, and many types of infections, such as those caused by *Staphylococcus aureus*^25–27^. Osmotic stress has been linked to innate and adaptive immune responses ^28^, and a high-salt diet is linked to multiple human pathologies, including high blood pressure, stroke, heart and kidney diseases, osteoporosis, stomach cancer, and obesity, as well as exacerbation of inflammatory diseases such as rheumatoid arthritis, psoriasis, and multiple sclerosis ^25^. Hyperosmolar hyperglycemic state is a diabetic crisis that leads to high rates of mortality^29^. Despite their clinical importance, the molecular mechanisms coordinating osmotic stress and cell death remain poorly understood.

Here, we discover fundamental mechanisms of how cells sense hyperosmotic stress to control cell fate. We identify a novel functional amyloid that assembles during hyperosmotic stress, discover a distinct cell death modality driven by this amyloid, and delineate mechanisms of RIPK3 activation under these conditions.

## RESULTS

### RIPK3 is activated by hyperosmotic stress independent of TNFR/RIPK1 signaling

We found that RIPK1 and RIPK3 are rapidly activated by NaCl-induced hyperosmotic stress in cultured mouse and human cell lines and primary mouse macrophages, as judged by RIPK1 autophosphorylation at Ser166, RIPK3 autophosphorylation at Ser227, and phosphorylation of MLKL at Ser358 by RIPK3 (Figure 1A-E, fig. S1A-E and 2). The differences in the hyperosmotic stress-induced activation kinetics and dose-dependence of RIPK1 and RIPK3 suggested the existence of two parallel mechanisms (for RIPK1 and RIPK3) sensing hyperosmotic stress (Figure 1A, 1B, 1D, fig. S1A-D). Similar results were obtained when Na_2_SO_4_, KCl, or sorbitol were used, suggesting that changes in osmolarity rather than changes in the concentrations of a specific ion are being sensed by RIPK1 and RIPK3 (fig. S1B-D).

**Figure 1.**
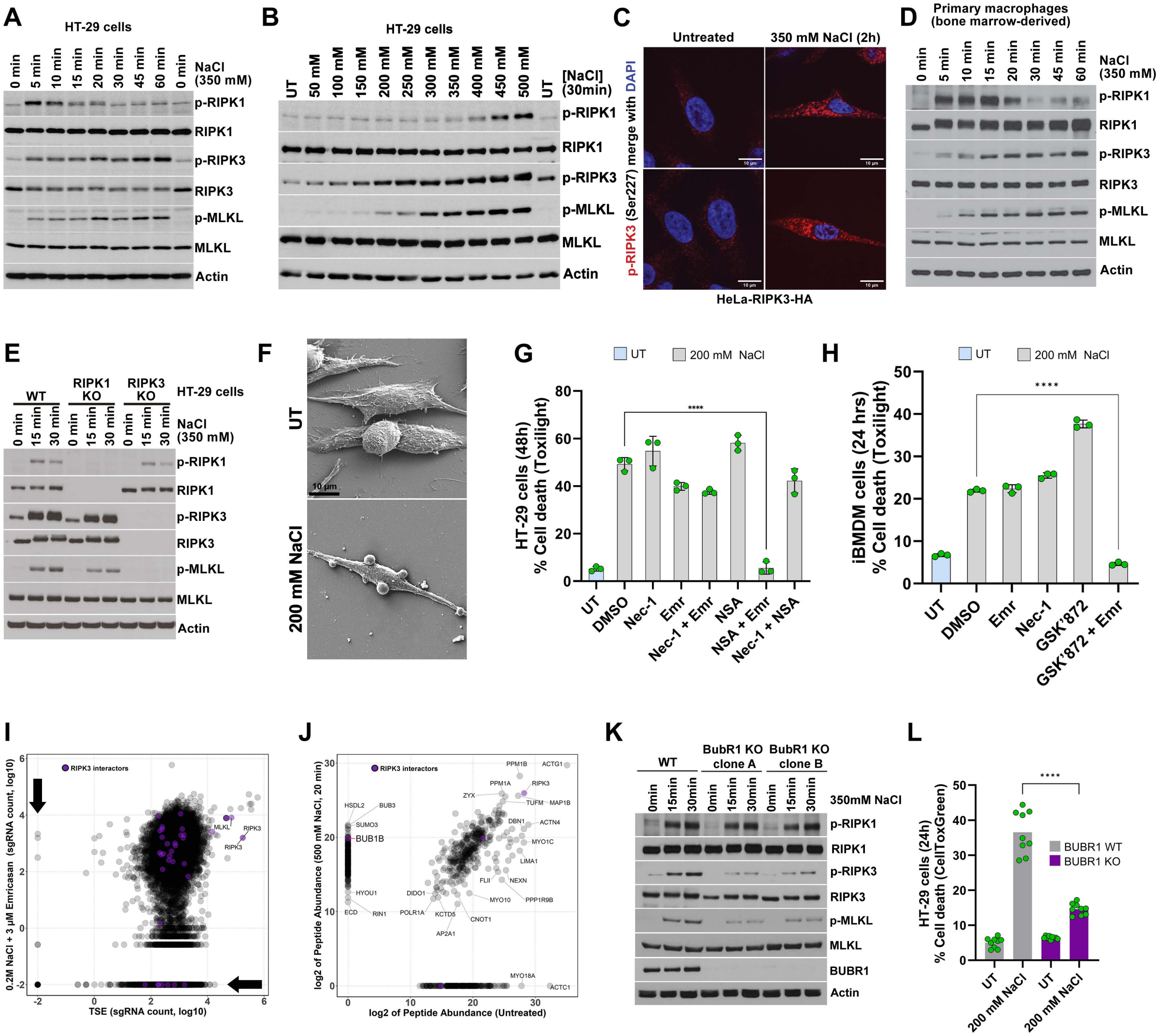
During hyperosmotic stress, BUBR1 mediates RIPK3 activation and a necrotic cell death that is mediated by MLKL and caspases. (A and B) HT-29 cells were treated as indicated, and cell lysates were immunoblotted with the indicated antibodies. (C) HeLa-RIPK3-HA cells were treated as shown, and cells were fixed in paraformaldehyde and stained for p-RIPK3 Ser227. (D) Bone marrow-derived macrophages and (E) HT-29 cells of the indicated genotypes were processed as in (A). (F) Scanning Electron Microscopy (SEM) analysis of MC38 cells treated with hyperosmotic stress shows necrotic morphology. (G, H) Cells were treated as indicated, and cell death was quantified. (I) Comparison of genetic signatures of necroptosis (TSE) and osmoptosis (200 mM NaCl). Two genome-wide CRISPR-based knockout screens were performed in HT-29 cells using the indicated treatments. sgRNA counts representing surviving clones are shown. Arrows highlight the genes whose knockout protects only from one type of cell death. (J) Mass spectrometry-based proteomics of immunoprecipitated GFP-RIPK3-Flag stably expressed in HeLa cells identifies BUBR1 as a RIPK3 interactor after hyperosmotic stress. Known RIPK3 interactors are indicated in purple. (K) HT-29 cells with the indicated genotypes were treated as shown, and cell lysates were immunoblotted with the indicated antibodies. (L) HT-29 cells of the indicated genotypes were treated as indicated, and cell death was quantified. Mean ± s.d. n=3. One-way ANOVA. UT: untreated; Nec-1: RIPK1 inhibitor; GSK’872: RIPK3 inhibitor, NSA: MLKL inhibitor; TSE: 20ng/ml TNF + 200 nM SM-164 + 5 µM Emricasan; p-RIPK1: phospho-Ser166; p-RIPK3: phospho-Ser227, p-MLKL: phospho-Ser358.

Notably, RIPK3 activation by hyperosmotic stress was largely independent of RIPK1 (Figure 1E, fig. S2A-E), TNFR1/TNFR2 (fig. S2F), caspase activity, IAPs (fig. S2G), and WNK kinase activity (fig. S2A and S2H). On the other hand, RIPK1 activation, but not RIPK3 activation, by hyperosmotic stress was potentiated by caspase and IAP inhibition (fig. S2G) and partially inhibited by RIPK3 loss-of-function (Figure 1E, fig. S2A, 2C).

Finally, a western blotting-based screen of 70 small-molecule compounds demonstrated a marked uncoupling between RIPK1 and RIPK3 activation downstream of hyperosmotic stress as judged by phosphorylation of MLKL at Ser358 and RIPK1 autophosphorylation at Ser166 (fig. S2I and 2J), further supporting the notion of two parallel mechanisms sensing hyperosmotic stress upstream of these kinases. These findings suggested that the necrosome is not involved in RIPK3 activation during hyperosmotic stress, as the necrosome is a RIPK1-dependent functional amyloid.

Our mass spectrometry-based phosphomapping experiments revealed that RIPK3 is phosphorylated at Thr224 following hyperosmotic stress (fig. S2K and S2L), which is located in the T-loop of RIPK3. Mutating Thr224 to phosphorylation-resistant Ala resulted in diminished activation of RIPK3, as judged by MLKL phosphorylation at Ser358 (fig. S2M). Overall, these findings reveal that hyperosmotic stress activates RIPK3 via a novel, TNFR/RIPK1-independent mechanism.

### Hyperosmotic stress induces RIPK3/MLKL- and caspase-dependent cell death

Interestingly, hyperosmotic stress induced a cell death that exhibited hallmarks of necrotic morphology (Figure 1F, fig. S3A, 3B), required persistence of the stress as judged by a wash-off experiment (fig. S3C), and was potently blocked by a dual inhibition of caspases and RIPK3/MLKL, but not by inhibition of RIPK1 (Figure 1G, 1H, fig. S3E-H). These features of cell death inhibition indicated that, while RIPK3/MLKL are required to execute this type of cell death, as in the necroptosis pathway, unlike in necroptosis, caspase inhibition was also required to block hyperosmotic stress-induced cell death, thereby readily distinguishing it from necroptosis.

In line with these findings, caspase-3 activation, but not Gasdermin D cleavage, was detected following hyperosmotic stress (fig. S4A and S4B). Cell death induced by hyperosmotic stress was also not blocked by ferrostatin-1 (inhibitors of ferroptosis) or CASP1 inhibitor Vx-765 (inhibitor of pyroptosis) (fig. S4C-E). Activation of both RIPK3 and caspase-3 was juxtaposed in situ; in other words, cells showed simultaneous activation of both, which is not a hallmark of either necroptosis or apoptosis (fig. S4F). Finally, our CRISPR/Cas9-based genome-wide knockout screens revealed that the genetic signature of the cell death induced by hyperosmotic stress versus the genetic signature of necroptosis has distinct components (Figure 1I, arrows). Together, our findings show that hyperosmotic stress induces a distinct form of cell death characterized by morphological features of programmed necrosis.

### RIPK3 activation by hyperosmotic stress is BUBR1-dependent

To determine the mechanism of RIPK3 activation during hyperosmotic stress, we performed a large-scale immunoprecipitation of GFP-RIPK3-Flag stably expressed in HeLa cells. Strikingly, the top kinase that co-immunoprecipitated with RIPK3 during hyperosmotic stress was BUBR1 (Figure 1J). BUBR1, a protein kinase that protects cells from aneuploidy, is an essential component of the mitotic checkpoint and a key regulator of the mitotic spindle, whose mutations predispose to cancer^30–33^. Recently, BUBR1 was linked to the cell death-independent function of RIPK1 in the context of chromosome segregation during mitosis^34^.

Notably, we found that hyperosmotic stress, but not necroptosis or pyroptosis, induced BUBR1 phosphorylation at Ser670, a marker of its activation^32,33^ (fig. S1A, S2D, S2G, S4A, S5A-C). We also found that targeting BUBR1 decreased hyperosmotic stress-induced activation of RIPK3, but not activation of RIPK1 (Figure 1K). Consistently, targeting BUBR1 either using CRISPR/Cas9-induced knockout or shRNA-mediated knockdown protected from cell death induced by hyperosmotic stress (Figure 1L, fig. S5D, and S5E). BUBR1 is known to be cleaved by caspases^35,36^. We found that hyperosmotic stress induced its cleavage in a caspase-dependent manner (fig. S5F), suggesting that caspases could modulate this kinase during hyperosmotic stress.

BUBR1 can be activated by microtubule-targeting compounds, such as paclitaxel and nocodazole^32^. Notably, we found that both compounds induced RIPK3 activation in a BUBR1-dependent manner, aligning with our findings that RIPK3 is activated downstream of BUBR1 during hyperosmotic stress (fig. S5G and S5H). RIPK1 was not activated by these compounds, suggesting that RIPK3 activation downstream of BUBR1 is independent of RIPK1 (fig. S5G). Inhibition of caspases by the pan-caspase inhibitor Emricasan enhanced cell death induced by paclitaxel, while a combination of the RIPK3 inhibitor GSK’872 and Emricasan protected cells from cell death induced by paclitaxel (fig. S5I).

Overall, these findings reveal an unexpected role for BUBR1 downstream of hyperosmotic stress and upstream of RIPK3 and cell death, and identify BUBR1 as a potential druggable target for therapeutic intervention in human diseases associated with disrupted ion homeostasis and osmotic stress.

### Osmosome, a distinct functional amyloid, is formed during hyperosmotic stress

Our live-cell imaging and immunofluorescence experiments revealed that hyperosmotic stress induces RIPK3-containing cytosolic structures (Figure 2A, 2B, Supplementary Video 1) reminiscent of the necrosome puncta^23,24,37–39^. Using mass spectrometry, we investigated the identities of proteins that enter the detergent-insoluble fraction of the proteome following hyperosmotic stress and following TNF-induced necroptosis. Notably, we found that the proteomic signatures of these two fractions have distinct components (Figure 2C). RIPK1 and RIPK3 were found in both fractions, while BUBR1 was found only in the detergent-insoluble fraction obtained from cell lines and primary macrophages treated with hyperosmotic stress (Figure 2D-F, fig. S6A). Interestingly, TBK1 and CASP8 became part of the detergent-insoluble fraction following hyperosmotic stress (Figure 2D-F).

**Figure 2.**
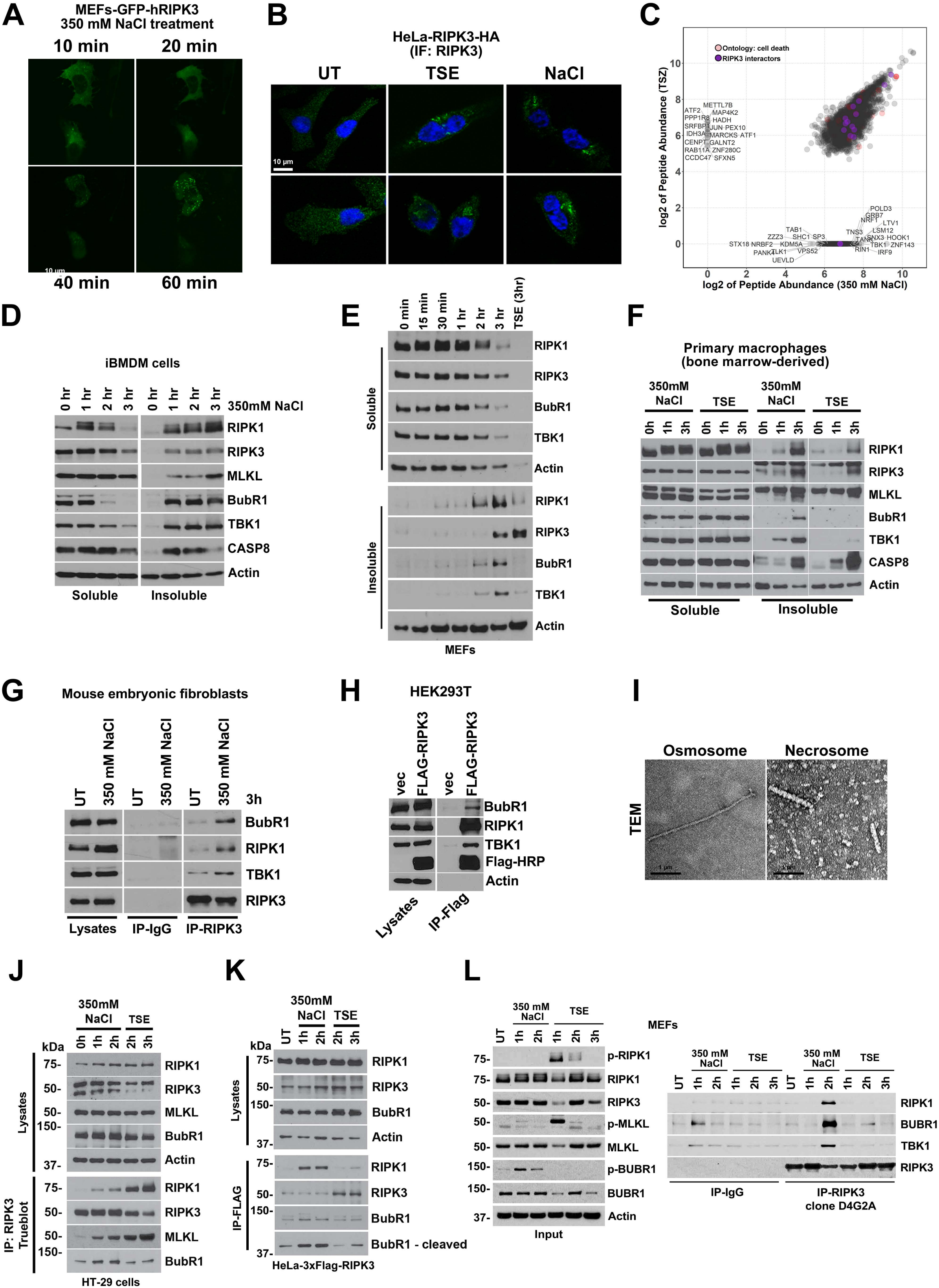
Hyperosmotic stress induces formation of a distinct molecular complex. **(A)** RIPK3 localizes to cytosolic puncta during hyperosmotic stress. Mouse embryonic fibroblasts (MEFs) expressing GFP-RIPK3 were treated as indicated, and cells were analyzed by live-cell imaging. **(B)** HeLa-RIPK3-HA cells were treated with TSE (T = 30 ng/ml hTNF, S = 0.2 µM SM-164, E = 5 µM Emricasan; 60min pre-treatment for S+E) and 350 mM NaCl for 2 hours. **(C)** Mass spectrometry-based proteomics signatures of proteins that translocate into the detergent-insoluble fraction of HT-29 cells following 350 mM NaCl or TSZ (TNF + SM-164 + zVAD.fmk) treatments for 3 hours. Known RIPK3 interactors are indicated in purple. **(D-F)** Osmosome components translocate into the detergent-insoluble fraction. Cells were treated as indicated, and detergent-soluble/insoluble fractions of the cell lysates were immunoblotted with the indicated antibodies. **(G)** Immunoprecipitation and immunoblotting of endogenous proteins in MEF cells show interaction between osmosome components. **(H)** HEK293T cells were transfected with 3xFlag-RIPK3 for 24 hours, and cell lysates were immunoprecipitated and immunoblotted with the indicated antibodies. **(I)** Transmission electron microscopy (TEM) images of negatively stained functional amyloids purified from HeLa-3xFlag-RIPK3 cell line following 350 mM NaCl (osmosome) or TSE (necrosome) treatments for 3 hours. **(J)** HT-29 cells were treated as indicated, and endogenous RIPK3 was immunoprecipitated using a monoclonal antibody and immunoblotted with the indicated antibodies. **(K)** HeLa-3xF-RIPK3 were treated as in (G), cell lysates were immunoprecipitated with FLAG® beads and immunoblotted with the indicated antibodies. **(L)** MEFs were treated as indicated, and endogenous RIPK3 was immunoprecipitated using a rabbit monoclonal antibody (clone D4G2A) that can differentiate between the osmosome and the necrosome.

Pull-downs of recombinant and endogenous RIPK3 showed that it interacts with endogenous BUBR1, RIPK1, and TBK1 (Figure 2G, 2H). Consistently, GFP-RIPK3 and endogenous TBK1 co-localized in cytosolic puncta following hyperosmotic stress (fig. S6B). As the molecular complex that forms during hyperosmotic stress bears a unique molecular signature, defined by the presence of BUBR1, TBK1, and CASP8, we propose to term this functional amyloid - the osmosome, to distinguish it from the necrosome. In addition to being molecularly distinct, the osmosome also appears to be structurally distinct from the necrosome, as judged by transmission electron microscopy (Figure 2I).

Immunoprecipitation of FLAG-RIPK3, as well as endogenous RIPK3 following hyperosmotic stress and necroptosis, revealed BUBR1 presence in the osmosome, but not necrosome (Figure 4J-L). Remarkably, we found that a rabbit monoclonal antibody raised against RIPK3 can distinguish between osmosome and necrosome (Figure 4L), further highlighting the molecular distinction between these two functional amyloids. Overall, these results indicate that the necrosome and the osmosome are molecularly and mechanistically distinct signaling platforms.

Consistent with the notion that BUBR1 associates with this hyperosmotic stress-induced functional amyloid, GFP-BUBR1 localized to cytosolic puncta following hyperosmotic stress (Figure 3A, Supplementary Video 2). Hyperosmotic stress induced puncta positively stained with Thioflavin T, an amyloid probe, consistent with the notion that these puncta represent an amyloid-like structure, similar to necrosome^23^ (Figure 3B). Notably, BUBR1 knockout prevented the formation of these puncta (Figure 3B). Consistently, unlike necrosome, which is known to be RIPK1-dependent^10,37,40,41^, osmosome formation was RIPK1-independent (Figure 3C, 4A-C) but BUBR1-dependent (Figure 3D, fig. S6C). In agreement with this notion, overexpression of GFP-BUBR1 enhanced osmosome formation (fig. S6D).

**Figure 3.**
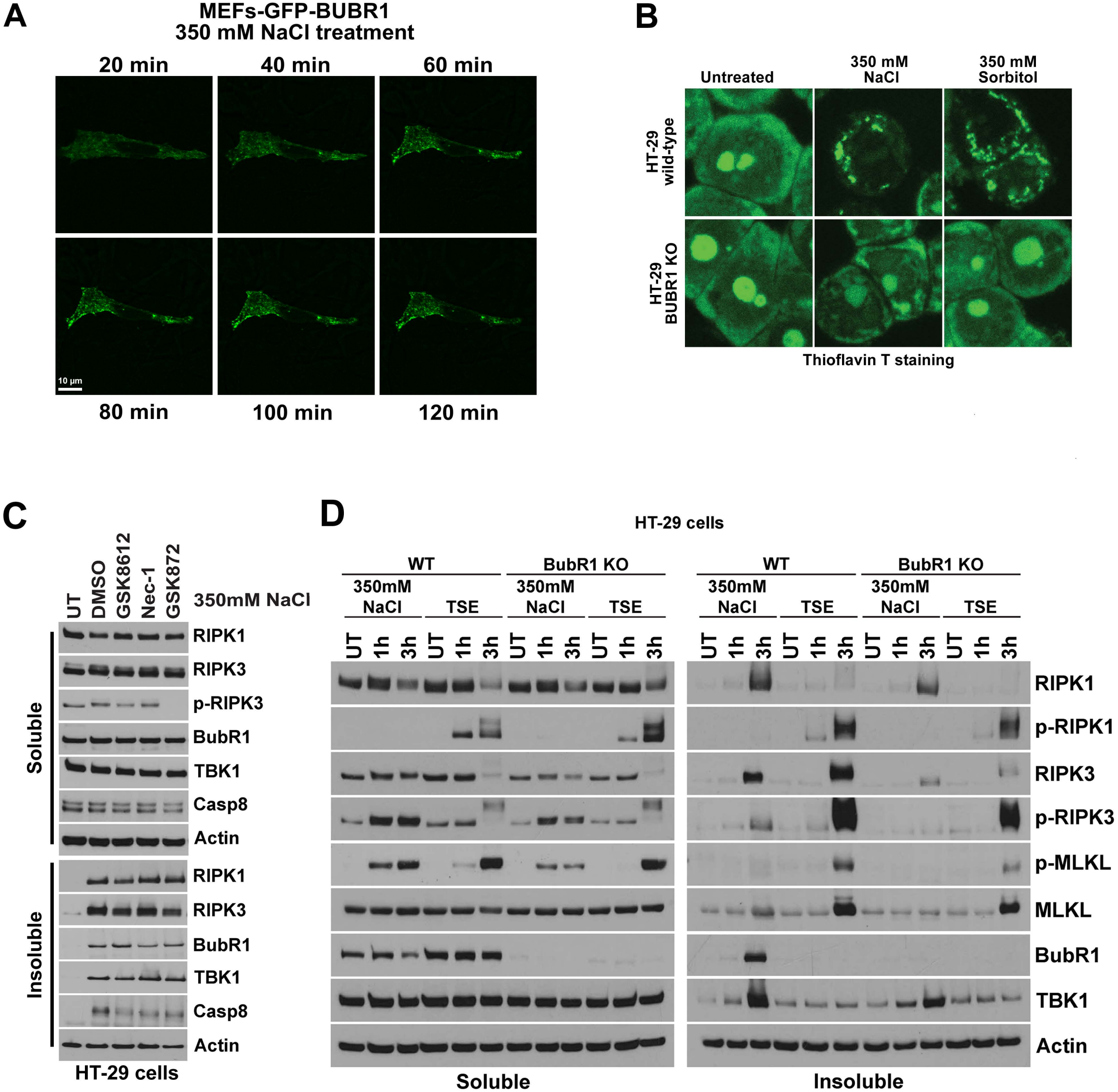
Osmosome formation is BUBR1-dependent. **(A)** MEFs were transfected with GFP-BUBR1, treated with 350 mM NaCl, and live-cell imaging was done at the indicated time points. **(B)** Thioflavin T staining of HT-29 cells reveals the role of BUBR1 in hyperosmotic stress-induced functional amyloid formation. **(C)** HT-29 cells were pre-treated with the indicated inhibitors for 1 hour and treated with 350mM NaCl for 3 hours. Detergent-soluble/insoluble fractions of cell lysates were immunoblotted as indicated. **(D)** Cells with indicated genotypes were treated with 350mM NaCl or TSE (T = 20 ng/ml TNF, S = 0.1 µM SM-164, E = 5 µM Emricasan) for the indicated time points and processed as in (C).

Moreover, we found that the RHIM domain, which is critical for RIPK3 activation by RIPK1, ZBP1, and TRIF^42–45^, was not required for hyperosmotic stress-induced RIPK3 activation (Figure 4D). On the other hand, the C-terminal region of RIPK3 was required for its activation by hyperosmotic stress (Figure 4D). Significantly, a RHIM domain mutation in RIPK3 blocked necrosome but not osmosome formation (Figure 4E).

**Figure 4.**
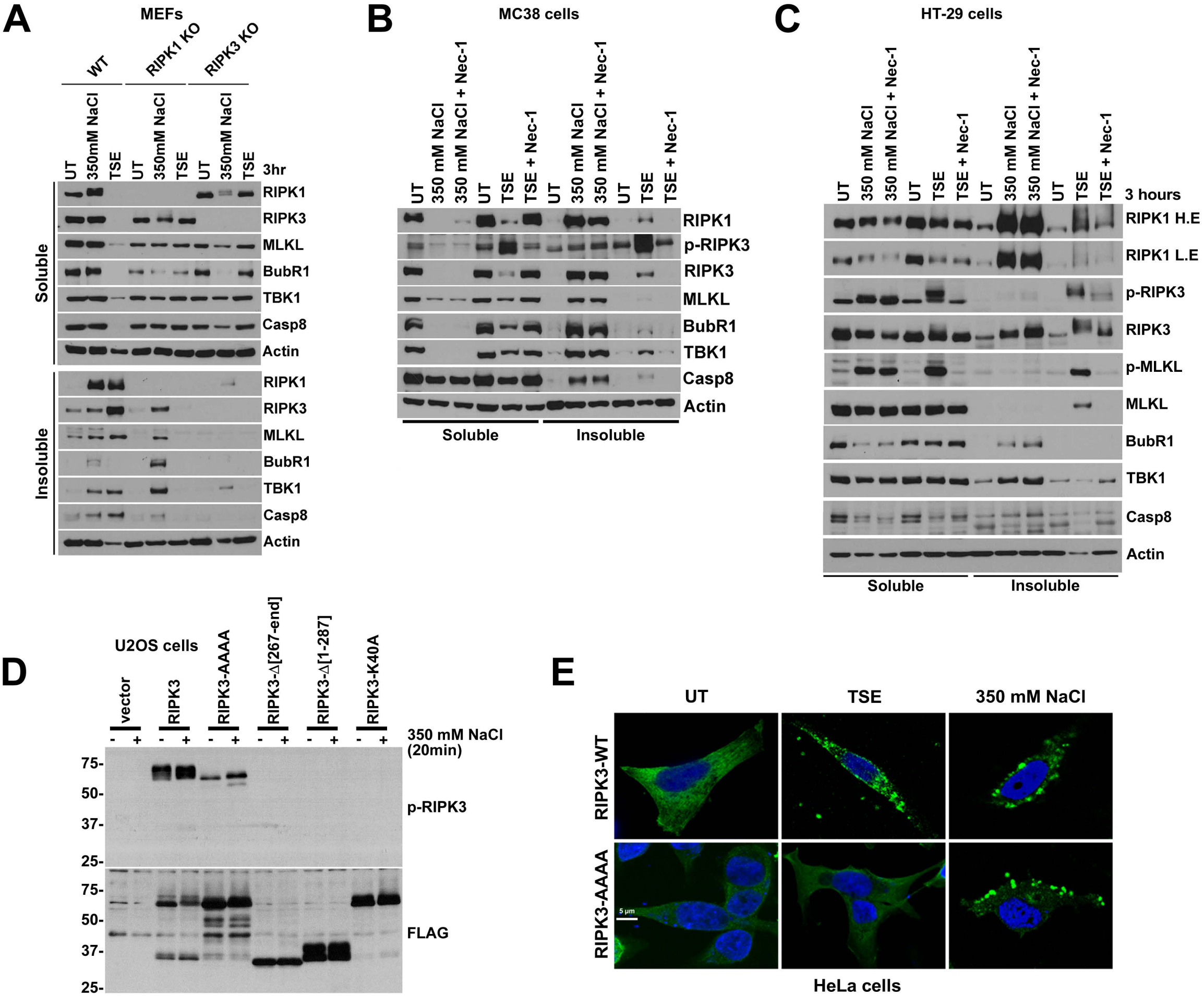
Osmosome formation and RIPK3 activation during hyperosmotic stress are independent of RIPK1 activity and the RIPK3 RHIM domain. **(A)** Cells with indicated genotypes were treated with 350mM NaCl or TSE (T = 20 ng/ml TNF, S = 0.1 µM SM-164, E = 5 µM Emricasan) for the indicated time points and processed as in (Figure 4C). **(B, C)** MC38 and HT-29 cells were treated with 350mM NaCl or TSE in the presence or absence of 50 µM Nec-1. Detergent-soluble/insoluble fractions of cell lysates were immunoblotted as indicated. H.E.: high exposure; L.E.: low exposure; KO: knockout. **(D)** U2OS cells were transfected with the indicated RIPK3 mutants and treated with 0.35mM NaCl for 20 minutes. Cell lysates were immunoblotted with the indicated antibodies. **(E)** HeLa cells were transfected with the indicated Flag-RIPK3 plasmids and treated with TSE (T = 30 ng/ml hTNF, S = 0.2 µM SM-164, E = 5 µM Emricasan; 1 hour pre-treatment for S+E) for 1 hour or 350 mM NaCl for 2 hours. Cells were fixed and analyzed by immunofluorescence following anti-Flag staining (green) and DAPI counterstaining (blue). WT: wild-type; AAAA: VQVG→AAAA RHIM domain mutant.

### Osmosome formation in patient tumors and mouse tumor xenografts

Osmosome formed in both primary cells, cancer cell lines, and immortalized cells (Figures 2-4). Remarkably, osmosome components were enriched in the detergent-insoluble fractions of lung and colon adenocarcinoma human patient biopsies but not in their normal tissue controls (Figure 5A, 5B). Similar results were observed with allografts of E0771 and xenografts of HT-29 cell lines, in which tumors, but not cultured cell line monolayers, showed osmosome formation (Figure 5C, 5D). Consistent with this, we found BUBR1-positive puncta in human lung adenocarcinoma biopsies but not in normal lung biopsies, where BUBR1 and RIPK3 co-localized (Figure 5E, 5F). These results suggest that the osmosome can form in tumors, consistent with the notion that tumors undergo hyperosmotic stress^46,47^, expanding our mechanistic understanding of the intra-tumor regulation of cell death.

**Figure 5.**
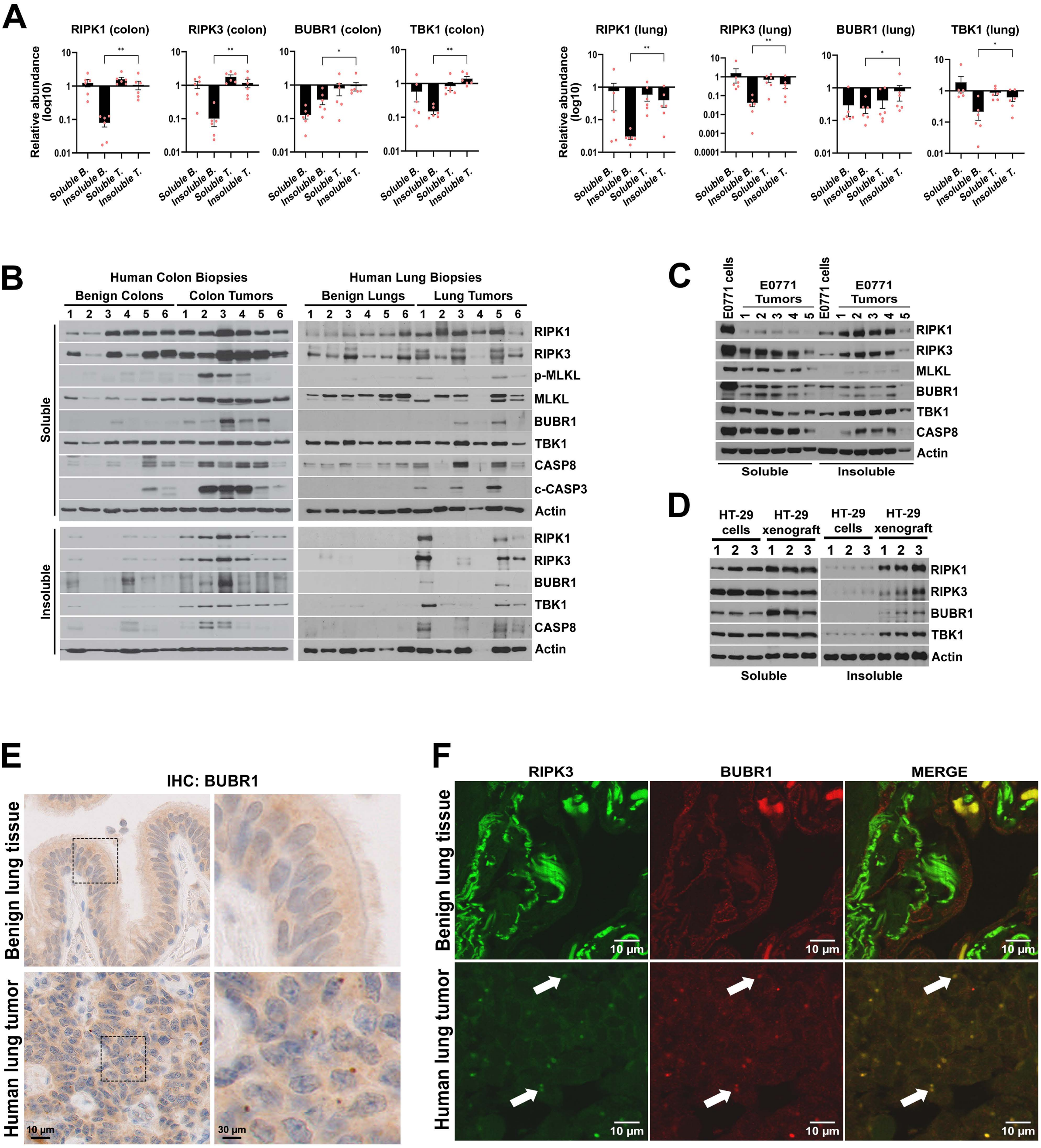
Osmosome formation in patient tumors and mouse tumor xenografts. **(A)** Relative abundance of RIPK1, RIPK3, BUBR1, and TBK1 in normal colon and lung versus tumor biopsies in detergent-soluble/insoluble fractions. (B: benign; T: tumor). **(B)** Human normal lung versus lung adenocarcinoma and normal human colon versus colon adenocarcinoma patient tumor biopsies were lysed, and detergent-soluble/insoluble fractions were immunoblotted with the indicated antibodies. **(C)** Detergent-soluble/insoluble fractions of cultured E0771 mouse mammary cells versus their tumor allografts were immunoblotted for the indicated antibodies. **(D)** as in (C), except that HT-29 cells versus their tumor xenografts were used. **(E)** BUBR1 forms puncta in human lung tumors, but not in control human lung biopsies. **(F)** RIPK3 and BUBR1 co-localize (white arrows) in foci in human lung tumors, but not in control human lung biopsies. Immunofluorescence staining for RIPK3 and BUBR1. Mean ± s.d., n=3. One-way ANOVA. UT: untreated; KO: knockout; IHC: immunohistochemistry; p-RIPK1: phospho-Ser166; p-RIPK3: phospho-Ser227, p-MLKL: phospho-Ser358; p-BUBR1: phospho-Ser670.

### Distinct molecular features of osmoptosis

Our results suggest that the osmosome is a novel functional amyloid that drives a distinct type of programmed necrotic cell death. We propose the term osmoptosis to describe this form of cell death, which we define as a hyperosmotic stress-induced necrotic cell death that is BUBR1-dependent, does not require RIPK1 kinase activity, and is independent of RIPK3 RHIM motif. While osmoptosis displays some features of necroptosis (MLKL activation) and apoptosis (caspase-3 activation), it does not fit the definitions of either necroptosis (blocked by MLKL inhibition) or apoptosis (blocked by caspase inhibition).

Importantly, a RHIM domain mutation in RIPK3 blocked necroptosis but not cell death during hyperosmotic stress (fig. S7A, 7B), consistent with the inability of this mutation to block osmosome formation, while potently blocking necrosome formation (Figure 4D, 4E).

Notably, we found that BUBR1 phosphorylation at Ser670 is a molecular marker specific to osmoptosis but not necroptosis, suggesting that the programmed necrotic cell death induced in human cells by hyperosmotic stress is not merely a combination of necroptosis and apoptosis (fig. S5A-C). In line with this notion, we found that osmoptosis and necroptosis exhibit highly distinct cytokine profiles (fig. S7C). Finally, we found that genomic DNA fragmentation occurs during osmoptosis but not during necroptosis (fig. S7D), consistent with the observation that necroptotic cell morphology in the presence of caspase activation was found only during osmoptosis.

## DISCUSSION

Our study deciphers the molecular mechanisms by which human cells sense hyperosmotic stress to control cell death. We discovered an unexpected pro-death role for BUBR1, a kinase known to play a role in cell survival and to guard genome integrity by ensuring high-fidelity chromosome segregation^57^. BUBR1 was found to be important for the assembly of the osmosome and for hyperosmotic stress-induced cell death downstream of RIPK3, yet the mechanisms by which BUBR1 activates RIPK3 remain elusive and require in-depth dedicated studies to delineate. This is primarily because BUBR1 is a weak kinase, and studying phosphorylation events regulated by this kinase is challenging. While our study delineates the mechanisms of osmosome formation, the mechanisms of RIPK3 activation by BUBR1 are under the scope of future studies.

This study identifies four key distinctions between the osmosome and the necrosome: (1) BUBR1 and TBK1 are present in the osmosome but absent from the necrosome; (2) osmosome formation is independent of RIPK1, whereas necrosome formation is not; (3) osmosome formation does not require the RIPK3 RHIM domain, while necrosome formation does; and (4) MLKL associates differently with the osmosome and necrosome in both mouse and human systems.

The main differences between osmoptosis, necroptosis, and apoptosis discovered so far are: (1) osmoptosis is characterized by cell death following formation of the osmosome, rather than necrosome; (2) osmoptosis and necroptosis have distinct gemomic signatures, as determined by CRISPR/Cas9-based forward genetics; (3) concurrent activation of RIPK3/MLKL and caspases occurs during osmoptosis, not necroptosis/apoptosis; (4) BUBR1 activation via phosphorylation at Ser670 occurs during osmoptosis, not necroptosis/apoptosis; (5) lack of membrane blebbing and formation of prominent necrotic bubbles, despite caspase activation, occurs only in osmoptosis, not necroptosis/apoptosis; (6) unlike necroptosis, osmoptosis does not require caspase inhibition to be induced; (7) RIPK1- and RHIM-independence is specific to osmoptosis, not necroptosis; (8) osmoptosis and necroptosis have highly distinct cytokine production profiles; (9) genomic DNA fragmentation occurs in during osmoptosis but not necroptosis.

It is worth noting that these nine hallmarks of osmoptosis cannot be achieved by a mere combination of necroptosis and apoptosis. The aforementioned differences between the cell death types and the two functional amyloids are summarized in Supplementary Tables 1 and 2 and fig. S10.

TBK1 inhibits RIPK1-mediated cell death downstream of TNF^48^. We found that TBK1 autophosphorylation at Ser172 responds to hyperosmotic stress in a concentration-dependent manner (fig. S1B, S1C, S2D, S5B, and S5C), suggesting that this kinase plays a role in the response to osmotic stress. Our findings suggest that TBK1, an important mediator of cellular response to infection^49^, associates with the osmosome and plays a role in the cellular response to disruption of osmotic homeostasis, which is known to occur during infections^50–56^. The role of TBK1 in osmosome formation will be determined in future studies.

Hyperosmotic stress induces DNA damage^58^, and the clonogenic survival test is an assay for determining cellular fitness to form a colony following DNA damage^59^. Interestingly, we found that BUBR1-knockout HT-29 cells subjected to hyperosmotic stress failed this test (fig. S8A and S8B). Thus, it is conceivable that the role of BUBR1 in the context of hyperosmotic stress is to trigger osmoptosis, eliminating cells that have suffered chromosomal missegregation or other types of DNA damage due to this stress, thereby guarding genome integrity.

A recent study by Veli et al. found that hyperglycemia-induced pancreatic β-cell death is RIPK1-independent^60^, suggesting that hyperglycemia-induced hyperosmotic stress could be inducing osmoptosis in the β-cells, which we show is also RIPK1-independent (Figure 1G, 1H). The role of osmoptosis in hyperglycemia-associated diseases, including that of diabetes, remains to be elucidated.

Our results reveal a previously unknown molecular mechanism of action of paclitaxel, a key component of chemotherapy regimens widely used for the treatment of breast, ovarian, and endometrial cancers^61,62^. As necroptosis is an immunogenic cell death that potentiates anti-PD-1 immunotherapy in preclinical models^63–65^, our findings suggest that cancer therapies involving paclitaxel could be immunogenic and, therefore, suggest a potential mechanism through which paclitaxel synergizes with immune checkpoint blockade immunotherapies.

Necrotic death in arterial cells is one of the hallmarks of malignant hypertension^66,67^. Interestingly, MLKL phosphorylation was found to be induced in lesions of advanced fibroatheroma of coronary arteries in atherosclerosis patients^68^, and RIPK3 activation has been linked to contributing to the progression of abdominal aortic aneurysm pathology^69^. Hypertension predisposes to atherosclerosis and increases ischemia and infarct risks^70^. Whether salt-induced hypertension sensitizes endothelial cells to osmoptosis, contributing to the pathophysiology of these diseases, remains to be determined. Future studies will determine whether targeting osmoptosis can be a viable therapeutic strategy to treat diseases linked to hyperosmotic stress.

Many infections (for example, influenza A virus, herpes simplex virus type 1 (HSV-1), *Streptococcus pneumoniae, Pseudomonas aeruginosa,* and *Plasmodium falciparum*) induce osmotic stress by either deregulating host ion channels or expressing their own ion channels and inducing supraphysiological ion influx^50–56^. For parasites, this disruption of osmotic homeostasis can serve as a molecular pathway for nutrient uptake, metabolic waste secretion, or an attempt to lyse the host cell to release replicated infectious particles^71^. Moreover, Na^+^ accumulation has been shown to occur at the sites of bacterial skin infections^72^. Thus, the disruption of osmotic homeostasis can be considered a marker of some infections. It is, therefore, conceivable that molecular machinery mediating osmoptosis acts as a sensor of such microbe-induced perturbations in the osmotic homeostasis to trigger the elimination of infected cells via osmoptosis.

Therefore, our findings suggest that RIPK3 signaling can sense microbial presence not only via protein-protein interaction^73,74^, or pathogen-specific pattern recognition (microbial molecules^75,76^ or viral nucleic acids^77–80^) but also via activation of osmotic stress, suggesting a new paradigm where cell fate-regulating machinery uses osmotic stress as a second messenger for sensing the presence of infections. In other words, the ability to sense the presence of infection by disrupting ion/osmotic homeostasis can be a type of functional feature recognition by the host immune system^81^.

Interestingly, we found that overexpression of viral ion channels can induce MLKL phosphorylation (fig. S8C). Notably, ion channels are proposed as an emerging antiviral target for several infections, including HIV-1, Influenza A, and SARS-CoV-2^82,83^. It is also conceivable that some non-enveloped viruses that require cell lysis for egress could trigger this lysis by activating the osmosome. Thus, inhibitors targeting its components, such as BUBR1, could be novel drug targets for antiviral therapies.

An article by Zhang et al.^84^ linked the NHE1 Na+/H+ antiporter, known to be activated by hyperosmotic stress^85^, to RIPK3 activation by this stress in L929 cells. We evaluated this finding in the context of our study and found that NHE1 inhibition partially reduced RIPK3 activation by hyperosmotic stress but enhanced RIPK1 activation and did not block osmosome formation (fig. S9). Overall, our findings suggest that NHE1-dependent RIPK3 activation by hyperosmotic stress is likely a mechanism parallel to the osmosome formation.

RIPK3 activation by hyperosmotic stress is RHIM-independent (Figure 4D), which was also shown by Zhang et al.^84^, and hyperosmotic stress does not result in CASP1 activation (fig. S4A). Moreover, osmoptosis does not depend on CASP1, as judged by GSDMD cleavage (fig. S4C-E). Based on these observations, we conclude that osmosome and osmoptosis are distinct from panoptosome and panoptosis^86,87^.

Human MLKL does not strongly associate with the osmosome, unlike mouse MLKL (Figures 2E, 2F, 2H, 3D, and 4A-C). This is consistent with the reports that human MLKL is stably recruited to the necrosome, while mouse MLKL is only transiently recruited to the necrosome^88^, as well as with the notion that necrosome and osmosome are distinct functional amyloids. In other words, this distinction in the recruitment of human/mouse MLKL to the necrosome/osmosome further highlights that these structures are distinct functional amyloids - human MLKL is transiently recruited to the osmosome. In contrast, mouse MLKL is stably recruited to the osmosome, while the opposite is true for the necrosome. Notably, we found that a rabbit monoclonal antibody can distinguish between osmosome and necrosome (Figure 4H), further highlighting the molecular distinction between these two functional amyloids.

This study suggests that intra-tumor induction of hyperosmotic stress may induce necrotic cell death via osmoptosis and, therefore, potentiate immune checkpoint blockade immunotherapies due to the immunogenic properties of necrotic cell death ^63^. Notably, intra-tumor injections of NaCl nanoparticles potentiate anti-PD-1 immunotherapy^63,89^, and high-salt diet and NaCl have recently been shown to augment CD8^+^ T cell function and promote anti-PD-1 and anti-CTLA-4 immunotherapies^90^. Whether this is due to the induction of osmoptosis will require future investigation. Future studies will determine whether the intra-tumor presence of the osmosome (Figure 5A-F) is a biomarker for tumor sensitivity to cancer immunotherapies.

In some disease models, inhibition of RIPK1 has been shown to yield no alleviation of the disease burden, despite RIPK1 activation^91–95^. This pattern is consistent with our observations in the context of osmosome formation and execution of osmoptosis versus necrosome formation and execution of necroptosis, suggesting that the pathogenesis of these disease models may be mediated by osmoptosis, whose blockade *in vivo* would require a dual inhibition of caspases and RIPK3/MLKL to protect from the cell death and the consequent disease burden.

In summary, our work identifies the osmosome as a novel functional amyloid that plays a role in the regulation of cell fate during hyperosmotic stress and defines new mechanisms that regulate RIPK3 and caspase activation to induce osmoptosis, a novel form of cell death (fig. S10). Our findings have broad implications in the context of diseases linked to the disruption of osmotic homeostasis, including those linked to hyperglycemia and infections that cause hyperosmotic stress.

## Acknowledgments

This work was in part supported by the National Institutes of Health (NIH), National Institute of General Medical Sciences (NIGMS) grant R35 GM146861 awarded to A.N. We are very thankful to Drs. Cheryl Lewis, Andrew Lemoff, and Marcel Mettlen for the crucial support they provided with tissue biopsy management and immunohistochemistry, proteomics, and confocal microscopy, respectively. Some of the diagrams were drawn using Biorender and LucidChart. We would like to acknowledge the assistance of the University of Texas Southwestern Tissue Management Shared Resource, a shared resource at the Simmons Comprehensive Cancer Center, which is supported in part by the National Cancer Institute under award number P30 CA142543 and the assistance of the UT Southwestern Electron Microscopy Core Facility and the NIH grants supporting the core (S10 OD021685-01A1 and S10 OD020103-01) and Quantitative Light Microscopy Core and the NIH grants supporting the core (1S10OD021684-01 and 1S10OD028630-01).

## Author contributions

Z.H., M.G.G., S.A., C.K., D.C.K., H.N., E.B., A.A., H.S.L., A.K.M., J.L., P.D., and R.J. performed experiments, collected data, and contributed to the manuscript preparation. J.Y., K.P., and B.R. supervised some of the experiments and data collection. Z.C. and C.X. performed immunohistochemistry and genome-wide CRISPR data analysis, respectively. A.N. conceived the project, designed and performed experiments, interpreted the data, and wrote the manuscript.

## Correspondence and requests for materials

should be addressed to Ayaz Najafov.

## Data availability

All data shown in this manuscript will be made public upon request.

## Code availability

All codes related to the analyses reported in this paper will be made public upon request.

## METHODS

### Materials and Reagents

The following small-molecule compounds were used in this study: SM-164 (SelleckChem, cat#: S7089), RIPK1 inhibitor Nec-1 ^12,96^(SelleckChem, cat#: S8641), RIPK3 inhibitor GSK’872 ^43^ (SelleckChem, cat#: 8465), necrosulfonamide (NSA) ^8^ (SelleckChem, cat#: S8251), Emricasan (SelleckChem, cat#: S7775), paclitaxel (Cayman Chemical, cat#: 10461), and nocodazole (Cayman Chemical, cat#: 13857). Protein A/G-Sepharose and Glutathione-Sepharose were purchased from Pierce. Luminol (cat#: A8511), p-coumaric acid (cat#: C9008), anti-Flag M2 agarose beads (cat#: M8823) were from Sigma. DMSO was from Santa Cruz Biotechnology (cat#: sc-20258). Lipofectamine 3000 (cat#: L3000015), Glutathione-Agarose beads (cat#: 16100), 1M Hepes pH 7.4 (cat#: 15630080), Nuclease-Free Water (not DEPC-Treated) (cat#: AM9937), SuperSignal™ West Atto Ultimate Sensitivity Substrate (cat#: A38556), Prolong™ Diamond Antifade Mountant with DAPI (cat#: P36966) were from Thermo Fisher Scientific. 10X Tris/Glycine/SDS Electrophoresis Buffer (cat#: 1610772), Tween 20 (cat#: 1610781), Stacking Gel Buffer for PAGE (cat#: 1610799), Resolving Gel Buffer for PAGE (cat#: 1610798), Precision Plus Protein™ Dual Color Standards (cat#: 1610394), nitrocellulose membrane (cat#: 1620115) were from Bio-Rad. Autoradiography films were from MTC Bio (cat#: A8815).

The following antibodies were used in this study: RIPK1 (Cell Signaling Technology, #3493); p-hRIPK1 (Cell Signaling Technology, #65746); p-mRIPK1 (Cell Signaling Technology, #31122); hRIPK3 (Abcam, ab56164); p-hRIPK3 (Cell Signaling Technology, #93654); p-mRIPK3 (Cell Signaling Technology, #91702), mMLKL (Cell Signaling Technology, #37705); hMLKL (Cell Signaling Technology, #14993; Abcam, ab183770); pan-MLKL (Cell Signaling Technology, #26539); p-hMLKL (Abcam, ab187091; Cell Signaling Technology, #91689); p-mMLKL (Cell Signaling Technology, #37333); BubR1 (Abcam, ab215351); p-BubR1 (Abcam, ab200062), TBK1 (Cell Signaling Technology, #38066); p-TBK1 (Cell Signaling Technology, #5483); Caspase 8 (Cell Signaling Technology, #4790); Cleaved Caspase 3 (Cell Signaling Technology, #9748); GFP (Cell Signaling Technology, #2955); Gasdermin D (Cell Signaling Technology, #39754); Anti-Tubulin (Sigma, T9026); Anti-β-Actin (Sigma, A5316); Anti-Flag (Sigma, F1804); Anti-Flag-HRP (Cell Signaling Technology, #86861); Anti-mouse IgG (Cell Signaling Technology, #7074); Anti-rabbit IgG (Cell Signaling Technology, #7076), Anti-rabbit IgG (H+L), F(ab’)2 Fragment (Alexa Fluor® 488 Conjugate) (Cell Signaling Technology, cat#: 4412), Anti-mouse IgG (H+L), F(ab’)2 Fragment (Alexa Fluor® 488 Conjugate) (Cell Signaling Technology, cat#:4408), Anti rabbit IgG (H+L), F(ab’)2 Fragment (Alexa Fluor® 594 Conjugate) (Cell Signaling Technology, cat#: #8889).

### Cell lines and growth media

Cell lines were purchased from ATCC. HEK293T, HeLa, U2OS, MC38, iBMDMs, BMDMs, L929, EO771, and MEF cells were grown in DMEM medium (Cytiva, cat#: SH30243.FS), with L-glutamine, 4.5 g/L glucose, and pyruvate. HT-29 cells were grown in McCoy’s 5A medium (Gibco, cat#: 16600-082, with L-glutamine). All media were supplemented with 10% FBS (GeminiBio, cat#: 900-208-500), 1X non-essential amino acids (Cytiva, cat#: SH30238.01), 1X Antibiotic/Antimycotic Solution (Sigma-Aldrich, cat#: A5955), and filtered through a 0.45 µm PES filter. Cells were cultured at 37°C in a humidified incubator with 5% CO2. Passages lower than 20 were used in all experiments. Cells were cryopreserved in Amsbio LLC CELLBANKER 1 Cryopreservation Media (Fisher Scientific: cat#: 50-256-6888).

### Isolation of primary bone marrow-derived macrophages (BMDMs)

BMDMs were prepared according to a published protocol ^97^ with minor modifications. Wild-type mice aged 6-8 weeks were euthanized by cervical dislocation following exposure to isoflurane. The skin was removed to expose the lower limbs. After separating the limbs from the body, the muscles were removed from the tibia and femur bones under sterile conditions. Bones were trimmed to remove epiphyses and access the bone marrow. Sterile PBS was injected into the bones at room temperature using a 20-gauge needle, 10-15 ml per bone. The suspension was collected, strained, and centrifuged at 500xg for 10 minutes at room temperature. The pellet was resuspended in 1 ml of cold ACK Lysis Buffer (Gibco, cat. #A1049201), incubated for 3 minutes on ice, then immediately 20 ml of PBS was added, and cells were centrifuged at 500xg for 10 minutes at room temperature. Cells were resuspended in 5 ml of RPMI medium supplemented with 10% FBS, 1x penicillin/streptomycin (Cytiva; cat#: SV30010), 1x sodium pyruvate, and 1x non-essential amino acids (Cytiva, cat. # SH30238.01). The cells were counted and seeded at 5 million per plate in non-coated 10 cm dishes. For differentiation from monocytes into macrophages, murine recombinant m-CSF (cat. # 315-02-10U) was added at 20 µg/ml to each plate. 48 hours later, m-CSF was added again to the old medium. 48 hours later, cells were detached by scraping and seeded for experiments.

### Human tumor and benign tissue samples

De-identified human benign lung and colon and lung and colon adenocarcinoma tumor specimens were obtained from the University’s Tissue Management Shared Resource. Patients were enrolled and consented to an Institutional Review Board-approved protocol. Frozen tissues (0.1 mg) were lyzed in 600 µl of NP-40 lysis buffer (25 mM HEPES (pH 7.5), 0.2% NP-40, 120 mM NaCl, 0.27 M sucrose, 5 mM EDTA, 5 mM EGTA, 50 mM NaF, 10 mM b-glycerophosphate, 5 mM sodium pyrophosphate, 0.1% BME, 1mM PMSF, 2X Complete protease inhibitor cocktail) using Bullet Blender Storm Pro (cat#: BTM24M) and Navy RINO Lysis Kit (cat#: NAVYR1). Tissue lysates were incubated on ice for 30 minutes and processed as described in the Detergent-Insoluble Fraction Preparation section. Formalin-fixed tissues were processed as in the Immunohistochemistry section.

### HT-29 cells tumor xenografts and EO771 tumor allografts

Prior to injection, HT-29 cells were harvested using trypsin-EDTA, washed twice with sterile phosphate-buffered saline (PBS), and resuspended in PBS at a concentration of 2 × 10⁶ cells/100 µL. Six-week-old male athymic nude mice homozygous for Foxn1^nu^ (Nu/Nu) were used for the xenograft studies (Jackson Laboratories, cat#: 002019). A total of 2 × 10⁶ HT-29 cells in 100 µL PBS mixture were injected subcutaneously into both flanks of each mouse. Tumor growth was monitored every 3 days using calipers, and tumor volume was calculated using the formula: volume = (length × width²)/2. Mice were euthanized when tumors reached 2000 mm³ or at the end of the study period (typically 2-3 weeks). Tumors were excised, weighed, and either snap-frozen in liquid nitrogen for subsequent detergent-soluble/insoluble fraction preparation. E0771 Cells were cultured in complete DMEM high glucose (4.5g/l) supplemented with L-glutamine (Gibco, cat#: 11965118), Sodium Pyruvate (1mM, Gibco, cat#: 11360070), 10% fetal bovine serum albumin (Peak Serum, cat#: PS-FB1) and penicillin/streptomycin (100 U/ml, Gibco, cat#: 15140-122). EO771 cells (5×10^4^) were mixed at a 1:1 ratio with Matrigel (Corning, cat#: CB-40230), and 50 μl was orthotopically implanted into the right 2/3 mammary gland of 8-week-old female C57BL6/J mice. Tumors were isolated and flash frozen in liquid nitrogen for subsequent detergent soluble/insoluble fraction preparation at around 200 mm^3^ volume.

### Molecular cloning and plasmids

Molecular cloning was performed using New England Biolabs restriction enzymes and T4 DNA ligase. Plasmids were transformed into chemically competent NEB Stable (for lentiviral plasmids, at 30^°^C) and DH5α *E. coli* cells (for non-lentiviral plasmids at 37^°^C). Plasmid purifications and extractions were performed using the QIAprep Spin Miniprep Kit (Qiagen, cat#27106) and QIAquick Gel Extraction Kit (Qiagen, cat#28704). Open reading frames for Influenza A virus (IAV) protein M2, SARS-CoV-2 virus protein pE, and Hepatitis C virus (HCV) protein p7 were cloned using gBlocks ordered from Integrated DNA Technologies, Inc. The gBlocks were ordered to contain an N-terminal KpnI site and a C-terminal NotI site, as well as a C-terminal FLAG tag with three glycine residues used as a linker between the proteins and the tag. The gBlocks were amplified by PCR and cloned into pcDNA5-FRT-TO-Hygro via KpnI+NotI. pLKO-shBUBR1 (TRCN0000194741) was purchased from Sigma. sgRNAs targeting hRIPK3 (TGATGTCGTGCGTCAAGTTA) and hBUBR1 (AGAGCTGTAGAAGCACTACA) were cloned into pSpCas9(BB)-2A-GFP (pX458) (Addgene, cat#: 48138^98^). pcDNA5-EGFP-AID-BubR1 was purchased from Addgene (cat#: 47330^99^). Cloned plasmids were amplified and purified using the ZymoPURE II Plasmid Midiprep Kit (Zymo Research, cat#: D4201).

### Generation of knockout cell lines using CRISPR/Cas9

Cells were transfected in 6-well plates with the pSpCas9(BB)-2A-GFP (pX458) (Addgene, cat#: 48138^98^) plasmids for 24 hours using Lipofectamine 3000 (3 µg plasmid DNA + 4.5 µl Lipofectamine 3000 + 250 µl blank DMEM). Cells expressing the highest levels of GFP were then sorted into 96-well plates (see Flow cytometry and FACS method section below). About 2-3 weeks later, the clones were expanded into 12-well plates, and duplicate plates were made. Cells were lysed in 2xSSB+BME (as described in the Total cell lysate analysis by western blotting section below), and lysates were screened for the knockout using western blotting.

### Flow cytometry and FACS

All flow cytometry experiments were performed at the University’s Cell Sorting Facility. Fluorescence-activated cell sorting (FACS) was done using a BD FACSAria II flow cytometer under sterile conditions using a 100 nozzle at 37°C. Cells were sorted (1 cell per well) into 96-well plates containing 150 µl of high-glucose DMEM or McCoy medium supplemented with 16% FBS, 1x NEAA, and 1x antibiotic/antimycotic. Cell death was quantified using eBioscience™ Fixable Viability Dye eFluor™ 780 (Thermo, cat#: 65-0865-14), using the manufacturer’s protocol.

### Hyperosmotic Stress Treatments

To induce hyperosmotic stress, cells were treated with 2M NaCl, Sorbitol, KCl, or Na_2_SO_4_ stock to attain a supplemented concentration of 350 mM for western blotting assays and 200 mM for cell death assays (on top of the salt concentration that is inherently present in the culture media at around ∼120 mM).

### Cell death and survival assays

For membrane permeabilization cell death assays, CellToxGreen® (Promega, cat # G8731; used at 1:2000 dilution) and ToxiLight™ Non-destructive Cytotoxicity BioAssay (Lonza, LT07-117) were employed. Cell viability was assessed using the CellTiter-Glo® Luminescent Cell Viability Assay (Promega, G7570) and the crystal violet assay. For the Toxilight™ assay, 12.5 µl of culture medium was collected in triplicate and mixed with an equal volume of the Toxilight™ reagent in 384-well plates. For cell death assays involving NaCl (100 mM), 10 µl of the cell culture medium was mixed with 20 µl of deionized water and 20 µl of Toxilight™ reagent to dilute the NaCl and avoid interference with the assay. Cell death was normalized to a 0.5% Triton X-100-treated control, which served as the “100% cell death” reference point. For the cell survival assay, CellTiter-Glo® reagent was either added directly to the medium or diluted 1:2 with DMEM and then added to the cells after aspirating the culture medium. Cells were lysed for 10 minutes in the dark at 25°C, and luminescence was measured. Cell survival was normalized to an untreated control, which served as the “100% survival” reference point. Controls, such as drug treatment alone, were included in these assays to rule out potential interference of the compounds with the luminescent assay reactions.

### Total cell lysate analysis by western blotting

Cells were seeded into 12-well plates and treated 24-48 hours later. Cells were rinsed with 4 ml cold PBS and lyzed in 200 µl of 2xSSB+BME buffer (150 mM Tris-HCl, pH 6.8, 4% SDS, 2% beta-mercaptoethanol, 0.01% bromophenol blue, 20% glycerol) or 2xSSB-BME buffer (150 mM Tris-HCl, pH 6.8, 4% SDS, 0.01% bromophenol blue, 20% glycerol) containing 1 µg/ml microcystin (Cayman Chemical, cat#: 10007188). The plates were heated at 90°C for 3 minutes, cooled down to room temperature for 5 minutes, and 1-2 µl of 1x benzonase (1:10 diluted with 50% glycerol from “10x” supplier stock to obtain “1x”; Santa Cruz Biotechnology, cat#: sc-202391) was added to the lysates to degrade genomic DNA for 5 minutes at room temperature, on a rocker. Total protein levels were normalized using the BCA kit (ThermoFisher Scientific; cat# 23225) or reducing agent-compatible BCA kit (ThermoFisher Scientific; cat# 23250). 20 µl of these whole cell lysates were loaded per well, for western blotting.

### Detergent-soluble/insoluble fraction preparation

Cells grown in 10 cm or 15 cm plates were lyzed in 0.6-0.8 ml NLB buffer (25 mM HEPES (pH 7.5), 0.2% NP-40, 120 mM NaCl, 0.27 M sucrose, 5 mM EDTA, 5 mM EGTA, 50 mM NaF, 10 mM b-glycerophosphate, 5 mM sodium pyrophosphate, 0.1% beta-mercaptoethanol, 1mM PMSF, 2X cOmplete™ protease inhibitor cocktail). Cell lysates were vortexed and incubated on ice for 30 minutes, vortexed, and centrifuged at 18,000xg for 15 minutes at 4°C. The supernatant was collected and mixed at a 1:1 ratio with 2xSSB+BME buffer (150 mM Tris-HCl, pH 6.8, 4% SDS, 2% beta-mercaptoethanol, 0.01% BromoPhenol Blue, 20% glycerol). The pellets were washed twice in cold 1 ml PBS (centrifuged at 18,000xg for 15 minutes at 4°C) and lyzed in 200 µl of Urea Buffer (3M urea, 150 mM Tris-HCl, pH 6.8, 4% SDS, 2% beta-mercaptoethanol, 0.01% BromoPhenol Blue, 20% glycerol) by shaking at 1200rpm at 90°C in an Eppendorf ThermoMixer for 10 minutes with a 10 µl filter-less plastic tip inside the 1.5ml tubes used as a pestle. The samples were cooled down to 37°C and treated with 2 µl of 1x benzonase (1:10 diluted with 50% glycerol from “10x” supplier stock to obtain “1x”; Santa Cruz Biotechnology, cat#: sc-202391) for 5 minutes at 37°C, 1200rpm, in an Eppendorf ThermoMixer. Before loading on the SDS-PAGE gels, the pestle was removed, and the samples were heated for 10 minutes at 70°C at 1200rpm and centrifuged at 18,000xg for 5 minutes at room temperature.

### Western Blotting

Total cell lysates (20-30 µg) or pull-down samples were heated at 70°C for 10 minutes in 1-1.5X SDS-PAGE sample buffer and subjected to 10% SDS-PAGE (37.5:1 acrylamide:bis-acrylamide). Proteins were electro-transferred onto nitrocellulose membranes for 2 hours at 0.4A in a Bio-Rad Trans-Blot 12-gel wet transfer tank submerged in a water bath. The membranes were blocked for 1 hour in TBST buffer containing 5% (w/v) skimmed milk and incubated with primary antibodies (1:2000 dilution) in TBST containing 5% (w/v) BSA + 0.05% NaN_3_ for 16 hours at 4°C, on a side-to-side rocker. Detection was carried out using HRP-conjugated secondary antibodies (1:2000 dilution, on a side-to-side rocker at room temperature) and using either a chemiluminescence reagent (2.5 mM luminol, 0.4 mM p-coumaric acid, 100 mM Tris-HCl, pH 8.6, 0.018% H_2_O_2_) or SuperSignal™ West Atto Ultimate Sensitivity Substrate (Thermo Scientific, cat#: A38556). Primary and secondary antibody washes were done 3 times, with 1x TBST (150 mM NaCl, 50 mM Tris-HCl, pH 7.5, and 0.1% Tween 20), 10 minutes each wash, on a side-to-side rocker at room temperature. ECL incubation was done for 2 minutes on a side-to-side rocker at room temperature.

### Colony formation assays

To determine colony formation fitness, cells were treated with 100 mM NaCl or 200 mM sorbitol ± 5 µM Emricasan + 2 µM NSA pre-treatment for 30 minutes, and 16-24h later, 500 live cells were counted and seeded in triplicate into 6-well plates. Cells were fed every 2-3 days with fresh medium for 2-3 weeks. Colonies were counted using ImageJ.

### Live-cell imaging microscopy

Cells were seeded onto glass-bottom plates at a density of 7×10^4^ cells per well, and 24 hours later, were transfected with GFP-BuBR1 or GFP-RIPK3 using Lipofectamine 3000. After 24 hours, cells were treated with 350 mM NaCl, and live-cell imaging was performed using a Nikon Spinning Disk Confocal CSU-W1 with a 40x air objective. Both brightfield and GFP fluorescence channels were captured at 15-minute intervals over a period of 3 hours. Throughout the live imaging process, the cells were maintained at 37°C and 5% CO_2_.

### Immunofluorescence microscopy

Cells were cultured on 70% ethanol-sterilized glass coverslips (AmScope, cat#: CS-R18-100). HeLa-FlpIn-Trex-GFP-hRIPK3-Flag cells were propagated in 2.5 µg/ml Blasticidin and 100 µg/ml Hygromycin and treated with 0.5 µg/ml of Doxycycline for 4 hours prior to the treatment to induce RIPK3 expression. Cells were fixed in 4% paraformaldehyde for 15 minutes, washed twice with PBS, permeabilized by a 5-minute incubation in 0.2% NP-40 in PBS, then blocked for 30 minutes using Blocking Buffer (5% Bovine Serum Albumin in TBST containing 0.1% Tween 20). Primary antibodies were diluted at 1:200 in Blocking Buffer, and the incubation was carried out overnight, with rocking at 4°C. Primary antibodies: rabbit anti-TBK1 1:200 (Cell Signaling Technologies, cat#: 38066S), rabbit p-Ser227-RIPK3 (Cell Signaling Technologies, cat#: 93654S). Coverslips were washed 3 times for 10 minutes with PBS containing 0.01% Tween 20 and 1% BSA, followed by a 1-hour incubation with the secondary antibody (Anti-rabbit IgG (H+L), F(ab’)2 Fragment (Alexa Fluor® 594 Conjugate), Cell Signaling Technology, cat#: 8889S) diluted at 1:1000 in the Blocking Buffer. Coverslips were washed 4 times for 10 minutes as before and mounted using Prolong™ Diamond Antifade Mountant with DAPI (Thermo Fisher Scientific, cat#: P36966). Images were obtained with a Nikon CSU-W1 dual camera spinning disc confocal microscope, magnification 100x, exposure time 1 second. Images were analyzed using Fiji ImageJ. Images are representative of at least 10 fields of view of each sample.

### Immunohistochemistry and immunofluorescence of tissue slices

Immunohistochemical analysis was conducted using the Dako Autostainer Link 48 system. Initially, the slides were baked at 60°C for 20 minutes, followed by deparaffinization and hydration. Heat-induced antigen retrieval was performed using the Dako PT Link. The tissue samples were treated with a peroxidase block, and antibody incubations were carried out at a 1:200 dilution. The staining was visualized with the EnVision FLEX visualization system. A Nikon SoRa spinning disk microscope was used for fluorescence microscopy.

### Thioflavin T staining

Intracellular amyloid structures were stained as previously^23^. Cells were cultured on glass coverslips, treated with 350mM NaCl, 350mM Sorbitol, or TSE (T = 20 ng/ml hTNF, S = 0.1 µM SM-164, E = 5 µM Emricasan; 30min pre-treatment for S+E) for 3 hours, and the amyloid-specific fluorescent probe Thioflavin T (ThT; Cayman Chemical, cat#: 32553) was added at 5 µM final concentration to the cells. 1 hour later, cells were fixed with 4% paraformaldehyde (Santa Cruz Biotechnology, cat#: sc-281692) for 15 minutes at room temperature, washed 3 times with PBS, and mounted using a Prolong™ Diamond Antifade Mountant with DAPI (Thermo Fisher Scientific, cat#: P36966). Zeiss LSM880 with Airyscan was used for fluorescence microscopy.

### Transfection experiments

MC38 or L929 cells were seeded into 6-well plates at 50% confluence. 24 hours later, cells were transfected with 7 µg of plasmid DNA (pcDNA5 empty vector, pcDNA5-IAV-M2-Flag, pcDNA5-SARS-CoV-2-pE-Flag, or pcDNA5-HCV-p7-Flag) using 10.5 µl of Lipofectamine 3000 and 250 µl of blank DMEM. 48 hours later, cells were lysed in 2xSSB+BME buffer (150 mM Tris-HCl, pH 6.8, 4% SDS, 2% beta-mercaptoethanol, 0.01% bromophenol blue, 20% glycerol) and cell lysates were analyzed by western blotting.

### Electron microscopy

For transmission electron microscopy (TEM), carbon grids with a 400-mesh size (Electron Microscopy Sciences #CF-400-Cu-50) were subjected to glow discharge using a PELCO easiGlow Discharge Cleaning System for 25 seconds. 5 µl of the purified fibril sample was applied to the grid and left to incubate for one minute before being removed with filter paper. The grid was then stained with 5 µl of filtered aqueous 2% uranyl acetate solution (Electron Microscopy Sciences #22400) for one minute; excess stain was absorbed using filter paper. After drying, the grid was imaged using a JEM-1400 Plus transmission electron microscope, equipped with a LaB6 source operating at 120 kV and an AMT-BioSprint 16M CCD camera.

### Genome-wide CRISPR-based Knockout Screens

Human Brunello sgRNA library (Addgene, #73178-LV) was used^100^. This library contains 76,441 sgRNAs targeting 19,114 genes (4 sgRNAs per gene), with 1000 non-targeting controls^100^. HT-29 cells were transduced at an MOI of 0.5 using 8 µg/ml polybrene, and the plates were spun at 1000xg for 60min at room temperature (spinfection). Two days later, cells were expanded and selected with 2 µg/ml puromycin for 2 weeks. The knockout library was treated with two rounds of either 200 mM NaCl + 3 µM Emricasan (30min pre-treatment with Emricasan) to induce osmoptosis or with TSE (100 ng/ml hTNF, 0.5 µM SM-164, 3 µM Emricasan; 30min pre-treatment for SM-164 and Emricasan) to induce necroptosis for 3 days (with daily feeding for 3 days to remove dead cells). Genomic DNA from the surviving cells was isolated (using Qiagen’s Tissue/Blood DNeasy kit, cat# 69504) and PCR was performed using Emerald Taq (Takara Bio, cat# RR310B) and P7 and P5 primers to amplify the sgRNA sequences, which were then subjected to next-generation sequencing on the Illumina NextSeq 500 with a read configuration of 100 bp, single-end. The fastq files underwent quality checks using FastQC (version 0.11.2, http://www.bioinformatics.babraham.ac.uk/projects/fastqc) and FastQ Screen (version 0.4.4, http://www.bioinformatics.babraham.ac.uk/projects/fastq_screen). The trimmed fastq files were mapped to the reference sgRNA library with a mismatch option set to 0 using MAGeCK. Read counts for each sgRNA were generated, and median normalization was performed to adjust for library sizes. Positively and negatively selected sgRNAs and genes were identified using the default parameters of MAGeCK.

### Proteomics

Samples were digested overnight with trypsin (Pierce) following reduction and alkylation with DTT and iodoacetamide (Sigma). Following solid-phase extraction cleanup with an Oasis HLB µElution plate (Waters), the resulting peptides were reconstituted in 10 µl of 2% (v/v) acetonitrile (ACN) and 0.1% trifluoroacetic acid in water. 2 µl of each sample were injected onto an Orbitrap Fusion Lumos mass spectrometer (Thermo Electron) coupled to an Ultimate 3000 RSLC-Nano liquid chromatography system (Dionex). Samples were injected onto a 75 μm i.d., 75-cm long EasySpray column (Thermo), and eluted with a gradient from 0-28% buffer B over 90 min. Buffer A contained 2% (v/v) ACN and 0.1% formic acid in water, and buffer B contained 80% (v/v) ACN, 10% (v/v) trifluoroethanol, and 0.1% formic acid in water. The mass spectrometer operated in positive ion mode with a source voltage of 1.5 kV and an ion transfer tube temperature of 300°C. MS scans were acquired at 120,000 resolution in the Orbitrap and up to 10 MS/MS spectra were obtained in the Orbitrap for each full spectrum acquired using higher-energy collisional dissociation (HCD) for ions with charges 2-7. Dynamic exclusion was set for 25 s after an ion was selected for fragmentation. Raw MS data files were analyzed using Proteome Discoverer v2.4 SP1 (Thermo), with peptide identification performed using Sequest HT searching against the human reviewed protein database from UniProt. Fragment and precursor tolerances of 10 ppm and 0.6 Da were specified, and three missed cleavages were allowed. Carbamidomethylation of Cys was set as a fixed modification and oxidation of Met was set as a variable modification. The false-discovery rate (FDR) cutoff was 1% for all peptides.

### Quantitative Real-Time PCR (qRT-PCR)

Total RNA was extracted using TRIzol™ Reagent (Thermo Fisher Scientific) according to the manufacturer’s instructions. Cells were lysed directly in TRIzol, and RNA was purified by phase separation with chloroform, followed by isopropanol precipitation. After washing the RNA pellet with 75% ethanol, it was air-dried and resuspended in RNase-free water. RNA concentration and purity were determined using a NanoDrop spectrophotometer (Thermo Fisher Scientific). cDNA was synthesized from 1 µg of total RNA using the EcoDry™ Premix with Random Hexamers (Takara Bio, Cat. #639547). The RNA was added directly to the lyophilized premix, incubated at 42°C for 1 hour, and heat-inactivated at 85°C for 5 minutes. qPCR was performed using SYBR™ Green PCR Master Mix (Applied Biosystems) on a QuantStudio™ 5 Real-Time PCR System (Thermo Fisher Scientific). Each reaction was run in triplicate with the following cycling conditions: 95°C for 2 minutes, followed by 40 cycles of 95°C for 10 seconds, 60°C for 30 seconds, and 72°C for 30 seconds. Gene expression levels were normalized to ACTIN using the ΔΔCt method, and results were expressed as fold change relative to control samples. To assess gene expression of inflammatory cytokines and chemokines, we used gene-specific primers as follows:

For CXCL1, the forward primer was 5′-AGGGAATTCACCCCAAGAAC-3′, and the reverse primer was 5′-TGGATTTGTCACTGTTCAGCA-3′. For CCL4, the forward primer was 5′-AAGCTCTGCGTGACTGTCCT-3′ and the reverse primer was 5′-GCTTGCTTCTTTTGGTTTGG-3′. For TNF, the forward primer was 5′-CAGAGGGCCTGTACCTCATC-3′, and the reverse primer was 5′-GGAAGACCCCTCCCAGATAG-3′. For IL-1β, the forward primer was 5′-AAGTACCTGAGCTCGCCAGTGA-3′, and the reverse primer was 5′-TGCTGTAGTGGTGGTCGGAGAT-3′. For IL-8, the forward primer was 5′-TCTGCAGCTCTGTGTGAAGG-3′, and the reverse primer was 5′-AATTTCTGTGTTGGCGCAGT-3′.

### Genomic DNA Fragmentation Assay

Cells were seeded in 10cm plates and treated as indicated for the indicated time points. Both floating and adherent cells were collected by gentle scraping and frozen at −80°C. Genomic DNA was isolated using the DNeasy Blood & Tissue Kit (Qiagen). DNA (2 µg) was resolved by electrophoresis on a 1.5% agarose gel in 1x TAE buffer (80V, 1.5 hours). DNA fragmentation was visualized using ethidium bromide under UV illumination, using the GelDoc Go Gel Imaging System.

### Live-Cell Imaging of Cell Death Using Incucyte® S3

Cells were seeded into 24-well plates and were treated the following day. Plates were imaged using the Incucyte® S3 Live-Cell Analysis System (Sartorius) with scans every 1 hour using a 10x objective, capturing phase contrast under the AI Scan module. Quantification of cell death was performed using the integrated AI Cell Health Analysis module, which applies a deep learning model to distinguish living and dead cells based on morphology. Cell death was expressed as the percentage of dead cells per total cell count of cumulative cell counts over time.

### Statistical and Bioinformatics Analysis

For all experiments, unless otherwise indicated, n was at least 3. Statistical analyses were performed using Prism (GraphPad Software). Data were analyzed using a one-way analysis of variance (ANOVA) test with a Bonferroni post-test. Student’s t-test was used for paired datasets. Data points are shown as means ± SEM.

---

**fig. S1.**
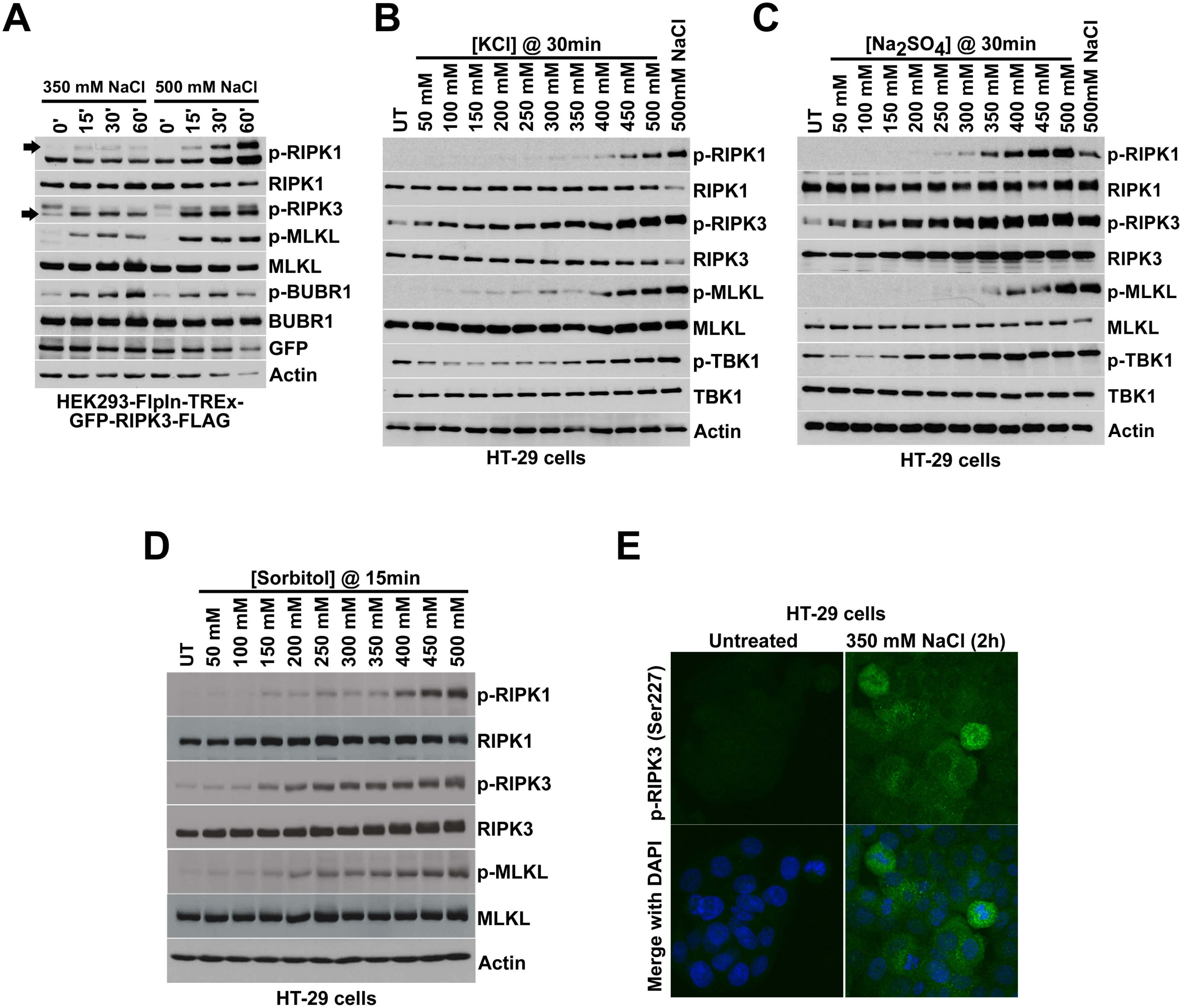
Hyperosmotic stress potentiates necroptosis and activates RIPK1 and RIPK3. **(A-D)** Cells were treated with NaCl, KCl, Na_2_SO_4,_ or sorbitol at the indicated concentrations and time points. Cell lysates were immunoblotted as indicated. **(E)** HT-29 cells were treated as indicated, and immunofluorescence was done using p-RIPK3 Ser227 antibody (a marker for RIPK3 activation).

**fig. S2.**
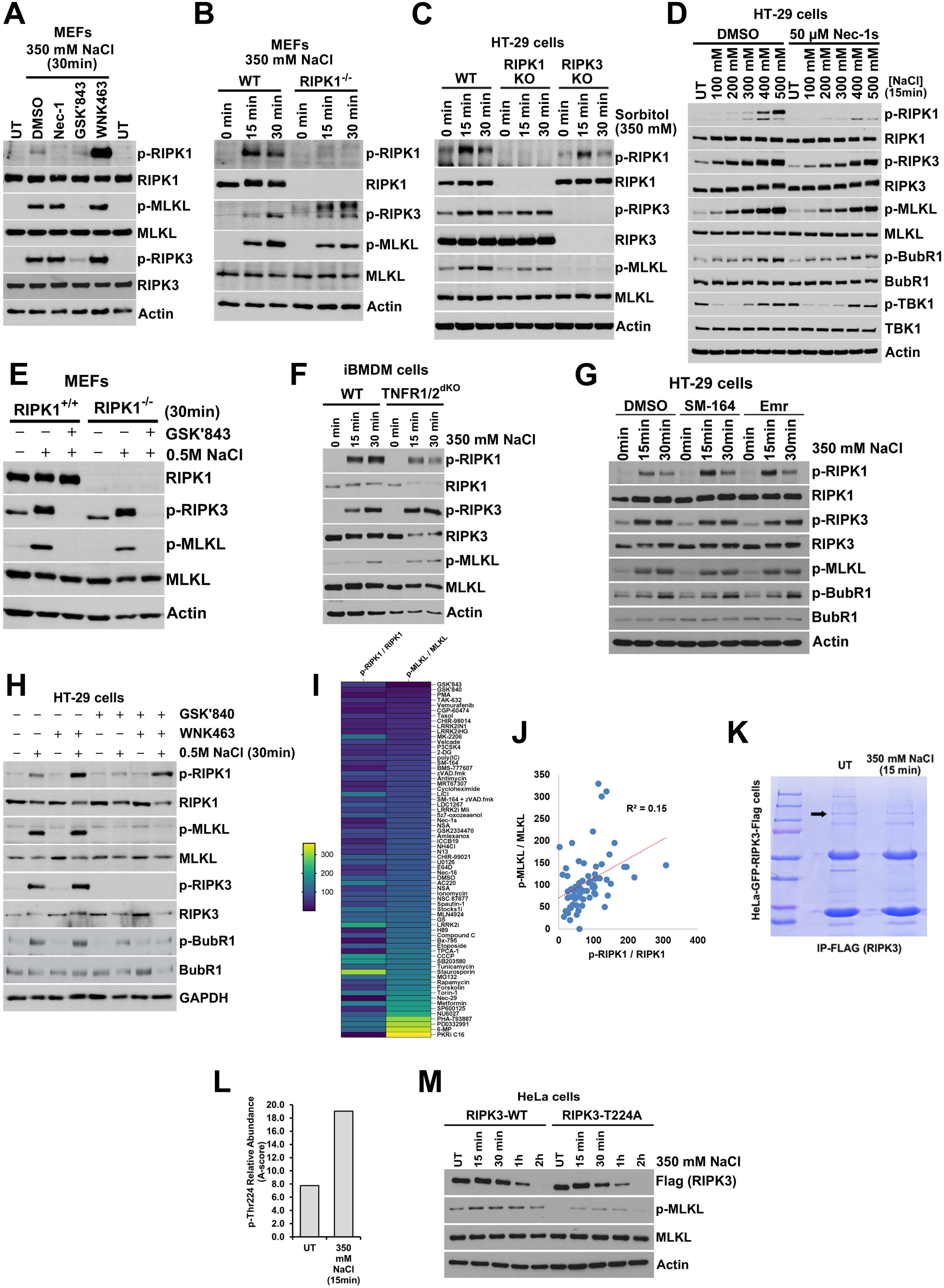
RIPK3 activation by hyperosmotic stress is independent of TNFR1, RIPK1, caspases, and WNK kinases, and involves its phosphorylation at Thr224. **(A-H)** Cells of indicated genotypes were treated as indicated, and cell lysates were immunoblotted with the indicated antibodies. **(I)** HT-29 cells were pre-treated with the indicated 70 compounds for 30 minutes and treated with 350 mM NaCl for 15 minutes. Cell lysates were immunoblotted with phospho-MLKL Ser358 and phospho-RIPK1 Ser166 antibodies and corresponding total MLKL and RIPK1 antibodies. The band intensities were quantified and normalized (phospho/total). **(J)** The values shown in (I) were correlated using R^2^ linear regression. Mass spectrometry-based phosphomapping of RIPK3 following hyperosmotic stress reveals changes in its phosphorylation. (K) HeLa-GFP-RIPK3-Flag cells were treated with 350 mM NaCl for 15min, and RIPK3 was purified using FLAG beads and stained with Coomassie Brilliant Blue. Arrow: The GFP-RIPK3-Flag band analyzed by mass spectrometry. (L) The band indicated with an arrow in (K) was analyzed by mass spectrometry to reveal phosphorylated residues. (M) HeLa cells were transiently transfected with RIPK3-WT and RIPK3-T224A mutant, and cell lysates were blotted with the indicated antibodies.

**fig. S3.**
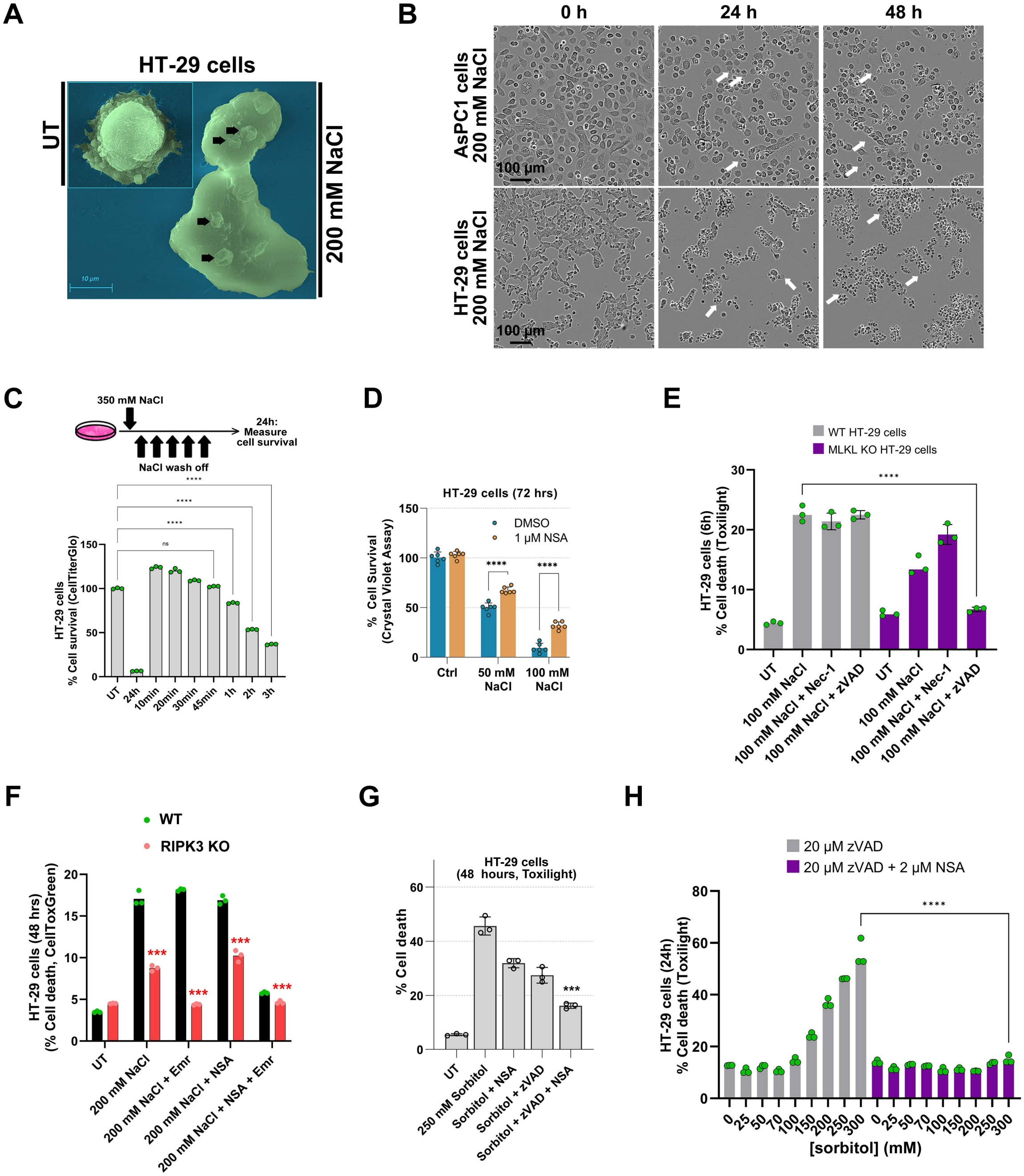
Hyperosmotic stress induces RIPK1-independent, RIPK3/MLKL- and caspase-dependent cell death. **(A)** HT-29 cells were treated with 200 mM NaCl for 3 hours, analyzed by Scanning Electron Microscopy (SEM), and pseudocolored. **(B)** Indicated cells were treated with 200 mM NaCl for the indicated time points, and live cell imaging was done using brightfield microscopy. **(C)** HT-29 cells were treated, the NaCl-containing medium was washed off as indicated, and cell survival was quantified using the CellTiterGlo™ assay. **(D-H)** Cells with indicated genotypes were treated, and cell death/survival was quantified using the indicated assays. N=3. Means ± s.d. One-way ANOVA. ***: p<0.001 for comparison with the UT (untreated) control.

**fig. S4.**
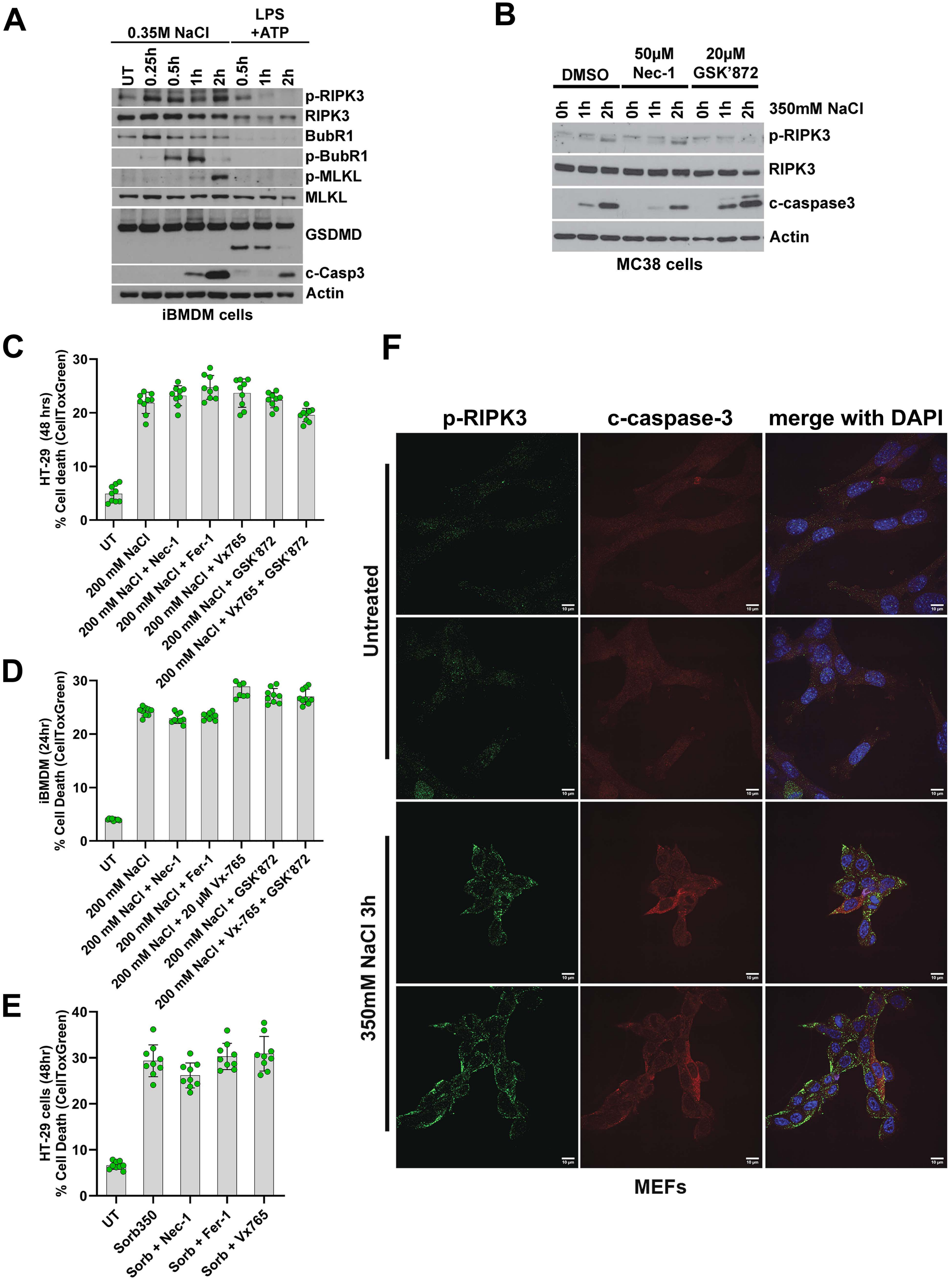
Further mechanistic insight into cell death induced by hyperosmotic stress, in comparison to pyroptosis and ferroptosis. **(A)** iBMDM cells were either treated with 350mM NaCl to induce hyperosmotic stress or with lipopolysaccharide (LPS) and ATP to induce pyroptosis, for the indicated timepoints, and cell lysates were immunoblotted with the indicated antibodies. **(B)** MC38 cells were treated as indicated, and cell lysates were immunoblotted using the indicated antibodies. **(C-E)** Indicated cell lines were treated as shown, and cell death was quantified using CellToxGreen. **(F)** MEFs were treated as indicated, and immunofluorescence was done for p-RIPK3 (phospho-Thr231/Ser232) and cleaved-caspase-3.

**fig. S5.**
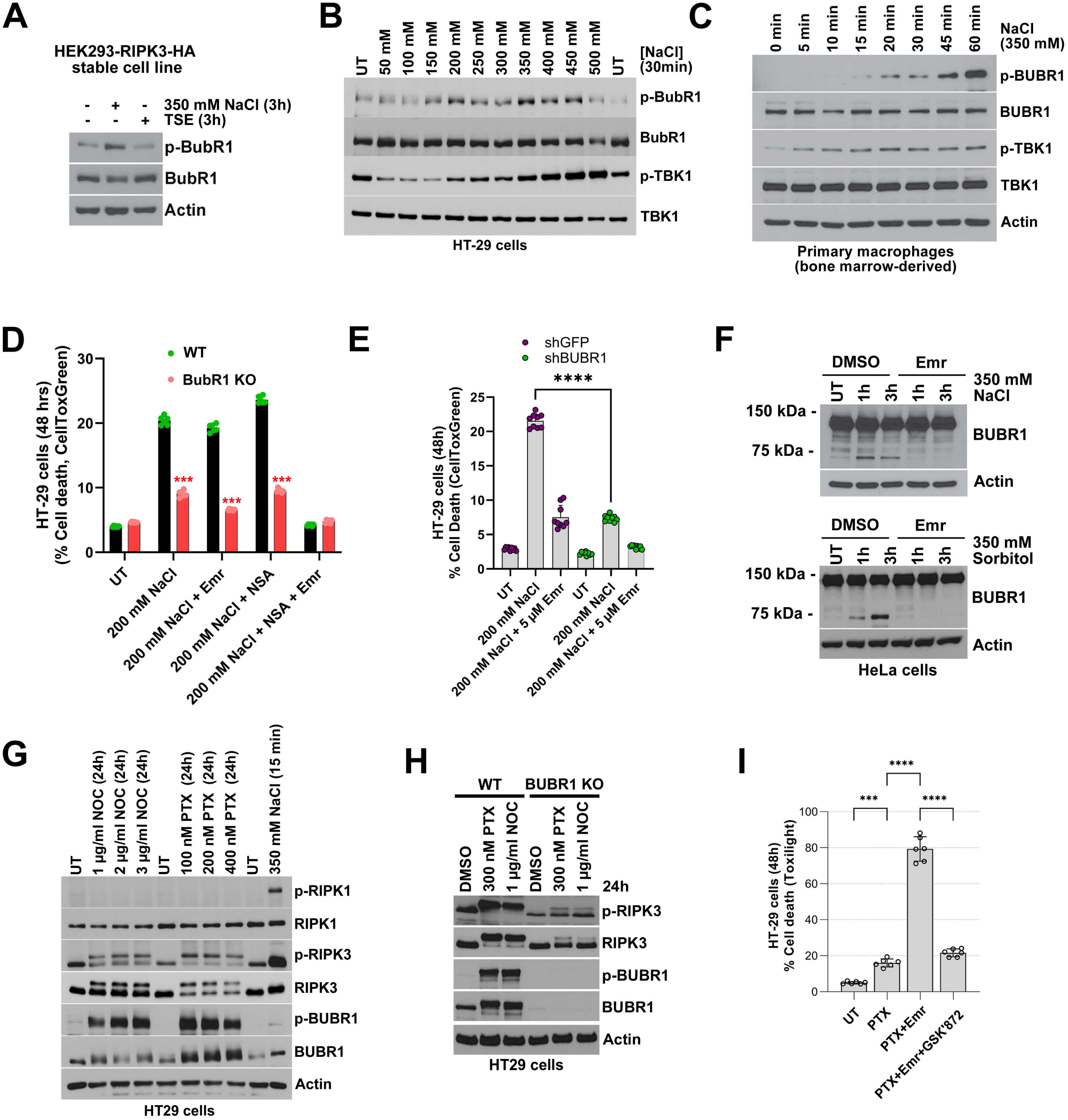
RIPK3 is activated downstream of BUBR1 during hyperosmotic stress and microtubule poisons. **(A-C)** Cells were treated as indicated, and cell lysates were immunoblotted with the indicated antibodies. **(D, E)** HT-29 cells with indicated knockouts or knockdowns were treated as indicated, and cell death was measured using CellToxGreen. **(F)** HeLa cells were pre-treated with 5 µM Emricasan followed by 350mM NaCl or sorbitol treatment for the shown time points. Cell lysates were immunoblotted as indicated. **(G, H)** HT-29 cells with the indicated genotypes were treated, and cell lysates were immunoblotted, as shown. **(I)** The effect of paclitaxel (PTX), Emricasan (Emr), and RIPK3 inhibitor (GSK’872) on cell death was determined using the Toxilight™ assay.

**fig. S6.**
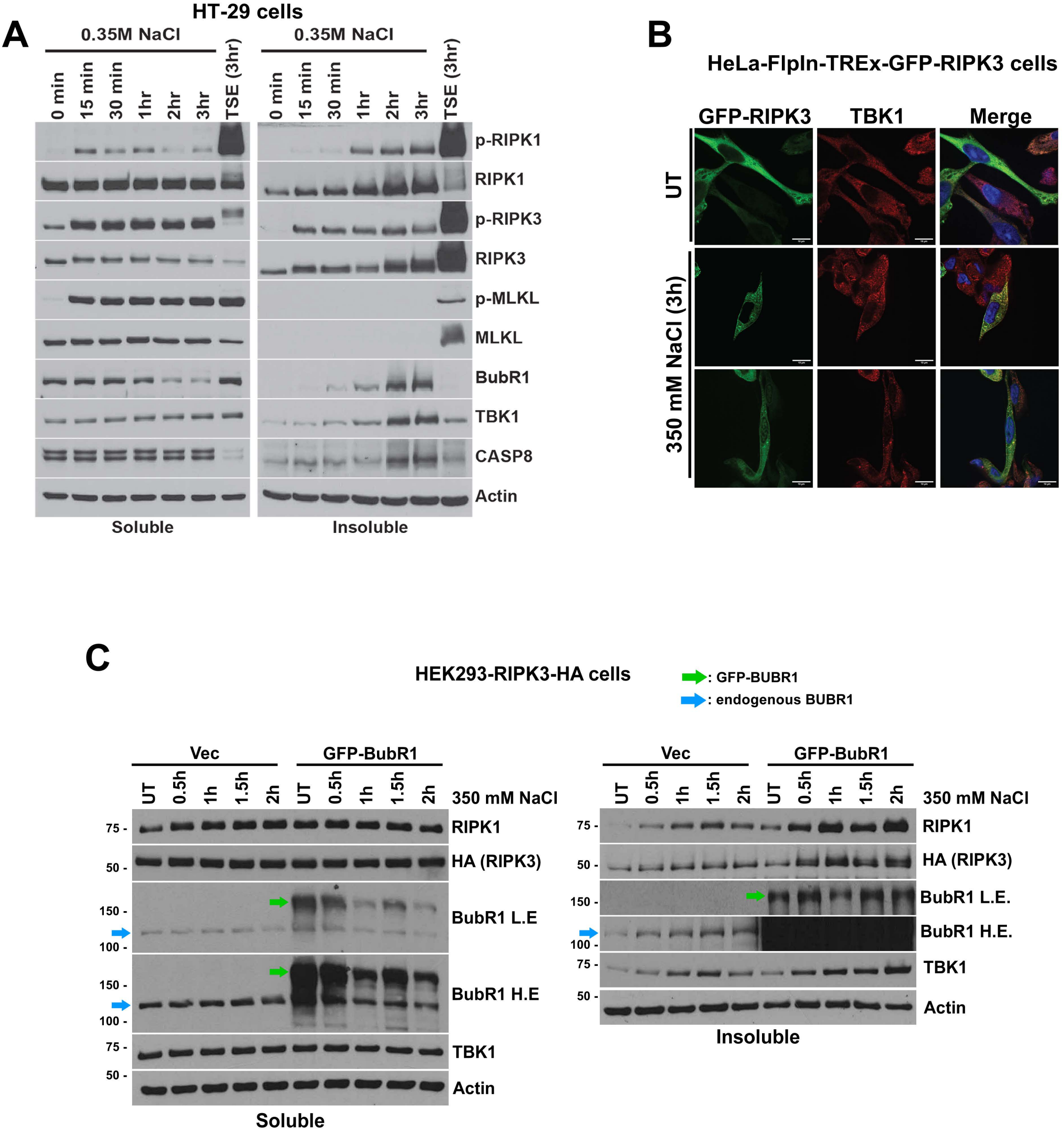
Osmosome is BUBR1-dependent. **(A)** Osmosome components translocate into the detergent-insoluble fraction. Cells were treated as indicated, and detergent-soluble/insoluble fractions of the cell lysates were immunoblotted with the indicated antibodies. **(B)** GFP-RIPK3 and TBK1 co-localize during hyperosmotic stress. HeLa-GFP-RIPK3 stable cell line was treated with 350mM NaCl, and immunofluorescence was done for endogenous TBK1. **(C)** Overexpression of GFP-BUBR1 enhances osmosome formation. HEK293-RIPK3-HA cells were transfected with GFP-BUBR1 and treated with 350mM NaCl, and detergent-soluble/insoluble fractions of cell lysates were immunoblotted with the indicated antibodies.

**fig. S7.**
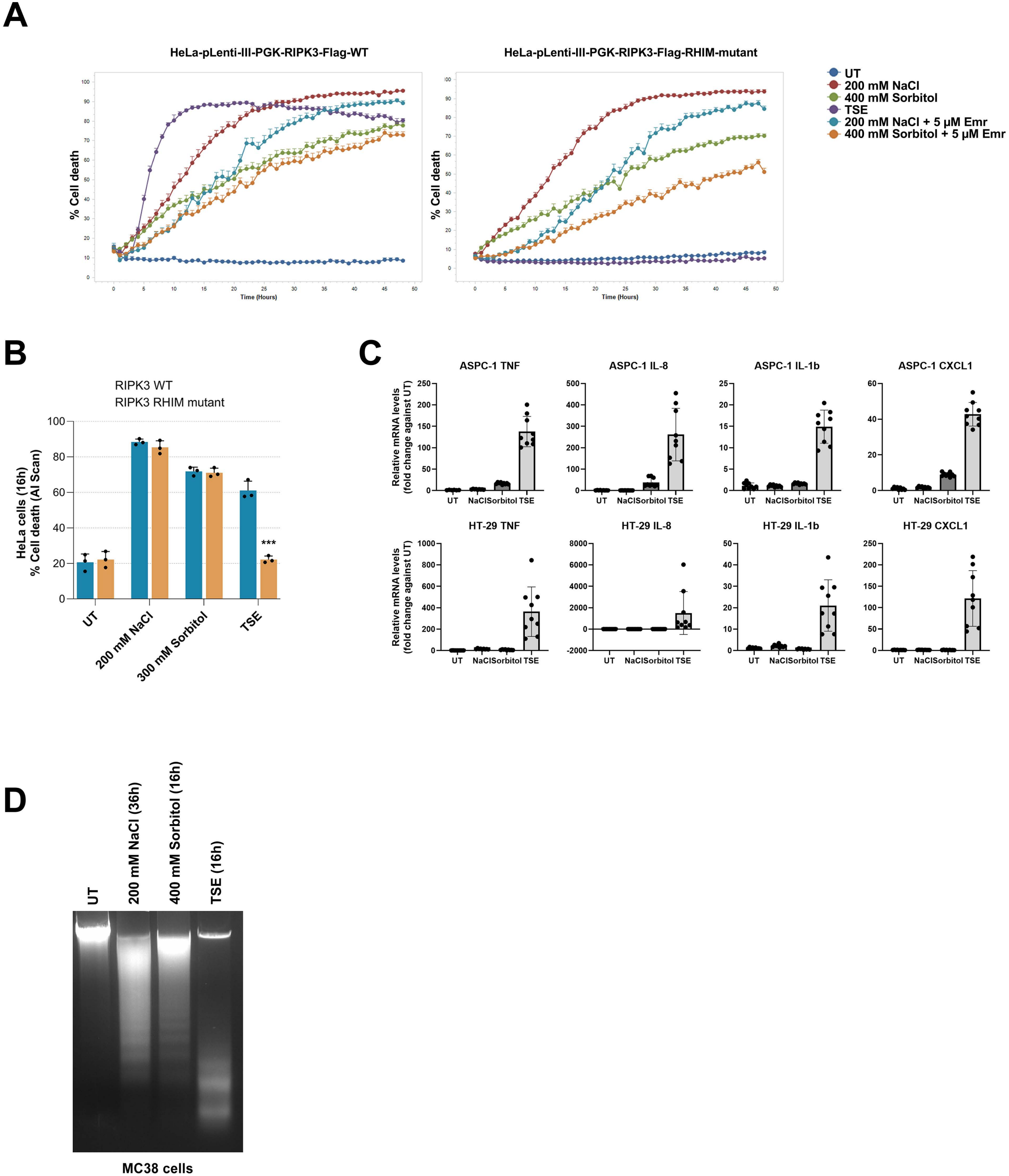
Osmoptosis is distinct from necroptosis, as it is independent of the RHIM domain of RIPK3, has a cytokine profile, and involves genomic DNA fragmentation. **(A)** HeLa cells transiently expressing indicated constructs were treated as indicated, and cell death was determined using the AI Cell Health module of Incucyte S3. Means ± S.D. N=12. **(B)** HeLa cells stably expressing the indicated constructs were treated as indicated, and cell death was quantified using the AI Cell Health module of Incucyte S3. Means ± S.D. N=12. **(C)** Cytokine profiles and genomic DNA fragmentation phenotypes of osmoptosis and necroptosis. AsPC-1 cells and HT-29 were treated with 200 mM NaCl (8 hours), 250 mM sorbitol (8 hours), and TSE (T = 20 ng/ml hTNF, S = 0.1 µM SM-164, E = 5 µM Emricasan) (4 hours), and mRNA levels of TNF, IL-8, IL-1β, and CXCL1 were quantified by qPCR. **(D)** Genomic DNA fragmentation profiles of the indicated cell lines following the indicated treatments, as visualized by agarose gel electrophoresis.

**fig. S8.**
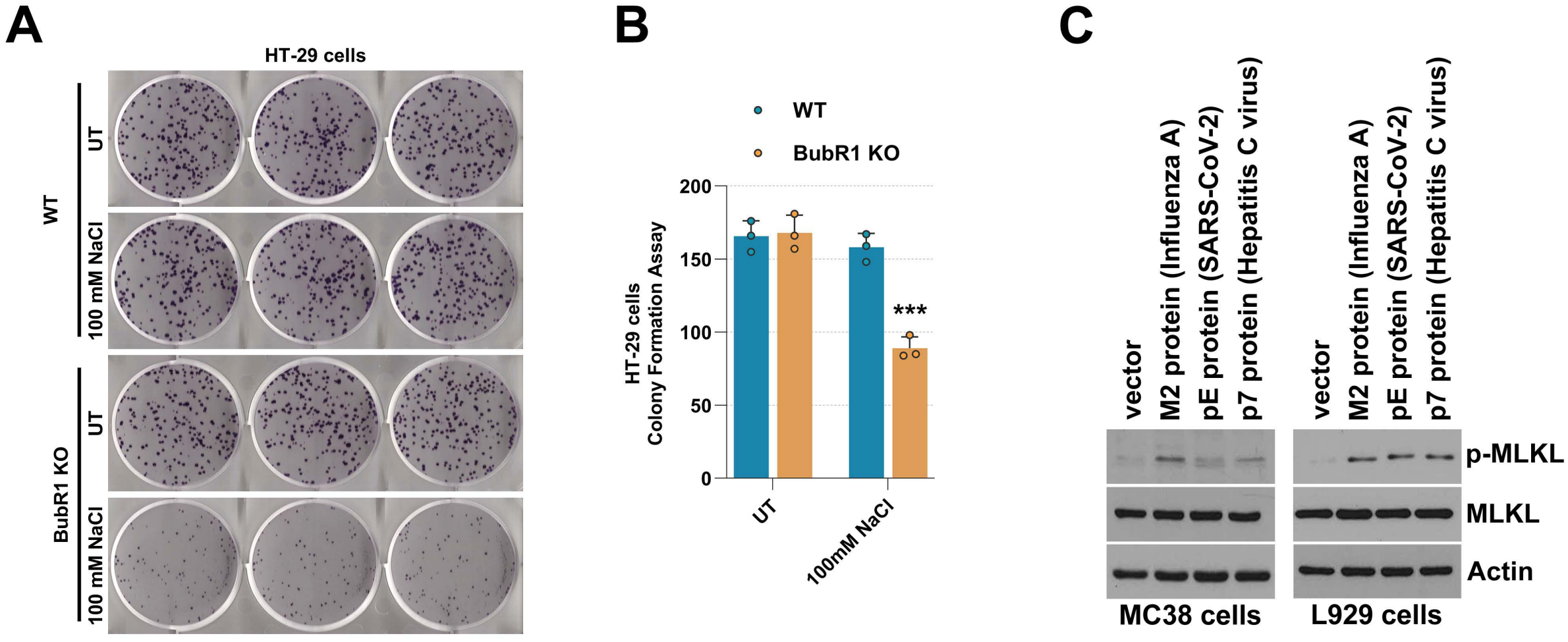
Insights into the role of BUBR1 during hyperosmotic stress and the effect of viral ion channel overexpression on RIPK3 activation. **(A)** Colony formation assay of HT-29 cells with indicated genotypes under indicated hyperosmotic stress conditions. 24h after treatment, 500 live cells (trypan blue-excluding) were seeded into 6-well plates, cultured for 2-3 weeks, and stained with crystal violet. The comparison was made between wild-type (WT) cells and BUBR1 knockout (KO) cells. The results show the colony-forming ability of the cells under hyperosmotic stress conditions. **(B)** MC38 cells and L929 cells were transfected as indicated with either the empty vector (Vec) or the viral ion channels (M2 – Influenza A virus protein M2, SARS-CoV-2 virus protein pE, Hepatitis C virus protein p7) for 48 hours, and cells were treated as indicated, and cell lysates were immunoblotted with the indicated antibodies. Mean ± s.d. n=3. One-way ANOVA; *** = p<0.01;**** = p<0.001.

**fig. S9.**
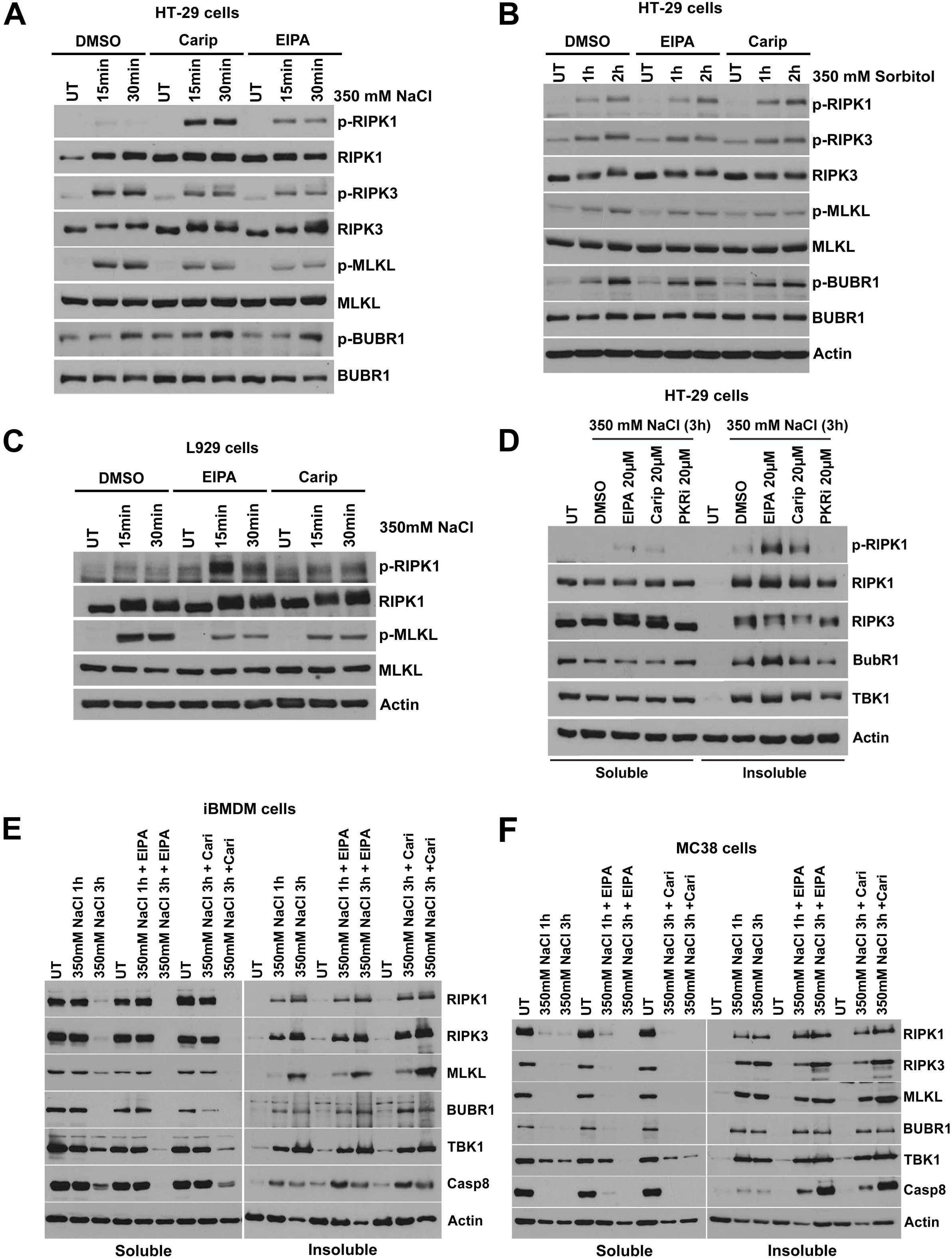
Role of NHE1 in activation of RIPK3 by hyperosmotic stress and formation of the osmosome. **(A)** HT-29 cells were treated as indicated with hyperosmotic stress (350 mM NaCl) in the presence or absence of NHE1 inhibitors - 20 µM Cariporide (Cari) or 20 µM EIPA (5-(N-ethyl-N-isopropyl)-Amiloride). Cells were pre-treated with the inhibitors for 30 minutes. Cells were treated as indicated, and cell lysates were immunoblotted with the indicated antibodies. **(B)** As in (A), except 350 mM Sorbitol was used. **(C)** As in (A), except L929 cells were used. **(D-E)** As in (A), except HT-29, iBMDM, and MC38 cells were treated as indicated, and detergent-soluble/insoluble fractions of the cell lysates were immunoblotted with the indicated antibodies.

**fig. S10.**
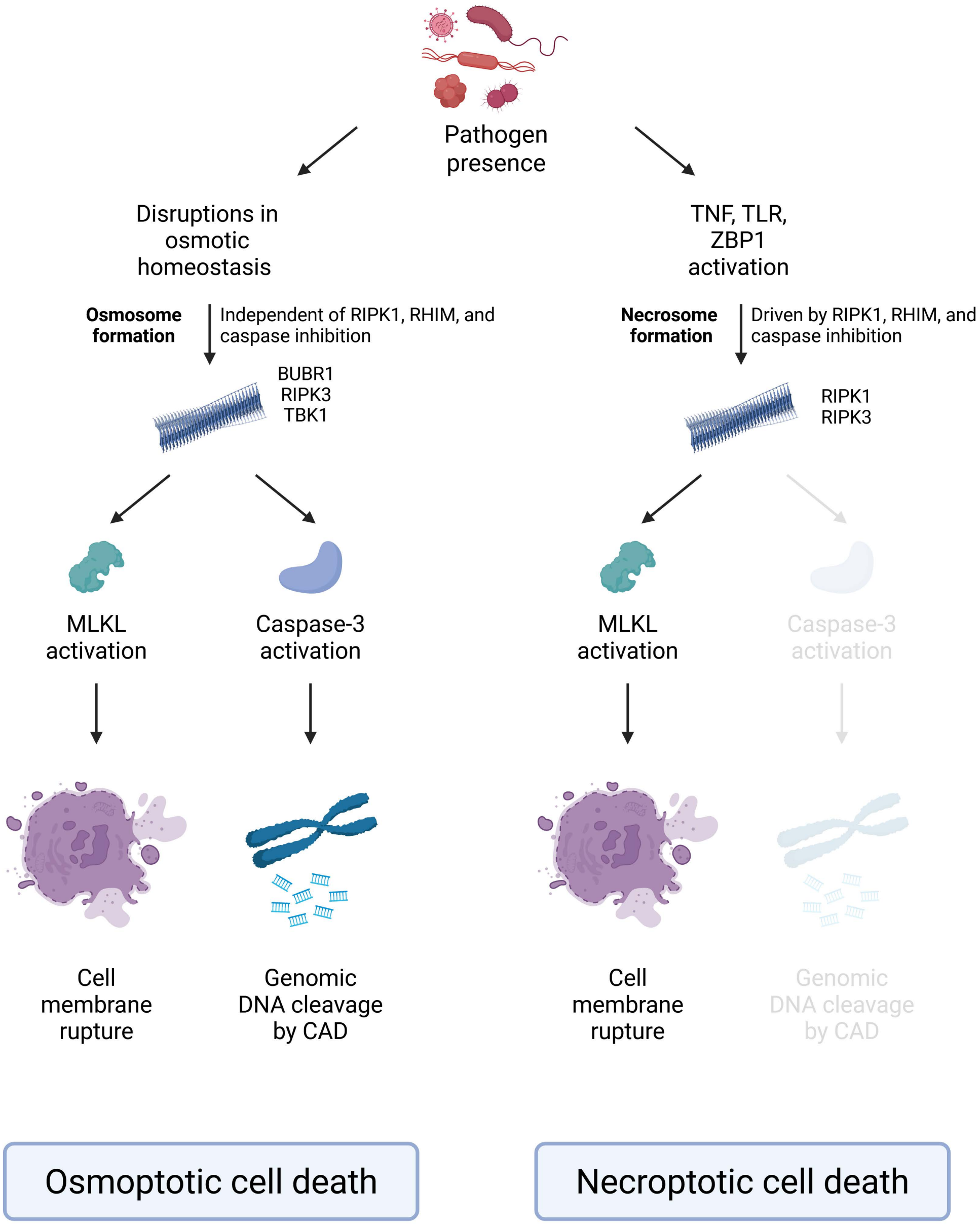
Schematic outline of the key differences between osmoptosis and necroptosis. Disruptions in osmotic homeostasis lead to osmosome formation, which is independent of RIPK1, RHIM, and caspase inhibition, and involves BUBR1, RIPK3, and TBK1. Osmoptosis involves MLKL and caspase-3 activation and genomic DNA fragmentation. Conversely, TNF, TLR, or ZBP1 activation triggers necrosome formation via RIPK1 and RIPK3 in a RHIM- and caspase inhibition-dependent manner, leading to MLKL activation, membrane rupture, but no genomic DNA fragmentation. In short, both pathways culminate in cell membrane rupture, but only osmoptosis exhibits genomic DNA fragmentation.

**Supplementary Table 1:** Mechanistic and phenotypic comparison of osmoptosis, necroptosis, and apoptosis.

|  | **Osmoptosis** | **Necroptosis** | **Apoptosis** |
|---|---|---|---|
| **Concurrent activation of MLKL and CASP3** | yes | no | no |
| **BUBR1 activation** | yes | no | no |
| **Osmosome formation** | yes | no | no |
| **Necrosome formation** | no | yes | no |
| **Needs caspase inhibition** | no | yes | no |
| **Inhibited by Nec-1** | no | yes | no |
| **Inhibited by GSK’872** | no | yes | no |
| **Inhibited by NSA** | no | yes | no |
| **RHIM-dependent** | no | yes | no |
| **Production of pro-inflammatory cytokines** | no | yes | no |
| **Genomic DNA fragmentation** | yes | no | yes |
| **Membrane blebbing** | no | no | yes |
| **Necrotic rupture of the membrane** | yes | yes | no |

**Supplementary Table 2:**
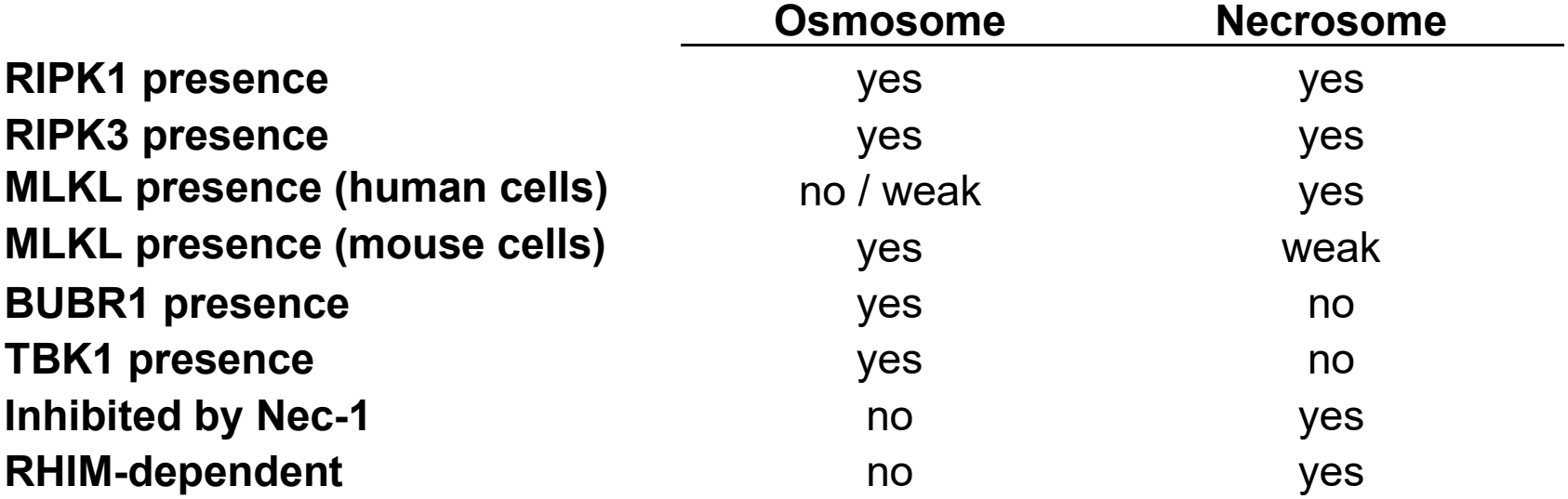
Mechanistic comparison of the osmosome and necrosome.

|  | **Osmosome** | **Necrosome** |
|---|---|---|
| **RIPK1 presence** | yes | yes |
| **RIPK3 presence** | yes | yes |
| **MLKL presence (human cells)** | no / weak | yes |
| **MLKL presence (mouse cells)** | yes | weak |
| **BUBR1 presence** | yes | no |
| **TBK1 presence** | yes | no |
| **Inhibited by Nec-1** | no | yes |
| **RHIM-dependent** | no | yes |

